# Terminal constraints from a bovine ultralong antibody CDR3 expand functional sequence space in an MCoTI-derived knottin library

**DOI:** 10.64898/2026.12.16.774399

**Authors:** Owen T. Porth, Cora Wendlandt, Kuok Yap, Sean Luk, Laura Williams, Kyle De Matias, Angela Song, Katie Traynelis, David Krum, Thomas Durek, Peta J. Harvey, David J. Craik, K. Dane Wittrup

## Abstract

Cyclotides are stable, disulfide-rich, backbone cyclic peptides that could prove valuable scaffolds for molecular recognition. Current display methods require linear fusion proteins, so cyclotide display libraries are generally linearized in their cyclization loop. As a result, this highly mutable loop remains underused for library diversification. Here, we developed a yeast surface display platform in which an MCoTI-I-derived library is linearized in a new loop and presented within a bovine ultralong (BUL) antibody scaffold. The BUL β-strand stalk constrains the peptide termini in close proximity, while library diversity is introduced into portions of both the cyclization and trypsin-binding loops. BUL constructs showed a modest increase in full-length-display relative to unconstrained constructs and yielded specific binders to four of seven tested antigens. Murine tumor necrosis factor (mTNF) binders were recovered from the BUL library but not from the unconstrained library and scaffold-swap experiments argued against direct participation of the BUL stalk in the paratope. Affinity maturation produced a variant that retained binding without BUL constraints. Nuclear magnetic resonance (NMR) analysis of the affinity-matured variant revealed a cis W15-P16 peptide bond and a flattened paratope, consistent with AlphaFold3 structural predictions. A cyclized derivative of the affinity matured clone and its linear knottin counterpart bound mTNF with similar kinetics and affinities of 400-500 nM. Epitope mapping, receptor-competition, and cell-based competition experiments further supported binding at a receptor-competitive site. These results establish BUL-mediated terminal constraint as a strategy for exploring MCoTI-derived sequence space while retaining access to cyclotide-compatible binding conformations.

## Introduction

Cyclotides are naturally occurring backbone cyclized disulfide-rich miniproteins that exhibit extremely high structural stability and could serve as desirable scaffolds for molecular recognition [1]. Display libraries based on kalata B1, EETI-II, and MCoTI-I or MCoTI-II (both hereafter referred to as MCoTI) have yielded binders to an array of targets using bacterial, yeast, phage, and mRNA display [2]. MCoTI-derived libraries have proven performant, having produced binders to targets including matriptase-1 [3], FXIIa [4], fibronectin [5], and CTLA-4 [6].

MCoTI is an attractive scaffold for binder design because it targets trypsin with high affinity and specificity, unlike kalata B1, which functions as a cell membrane disruptor [7]. This difference could make MCoTI mutants less prone to off-target interactions, although that property cannot be assumed for engineered variants. MCoTI is N-to-C terminally cyclized – unlike the closely related EETI-II knottin. Although EETI-II is extremely stable, it lacks the potential paratope space that the cyclization loop of MCoTI provides. In fact, the cyclization loop of MCoTI can accommodate complete substitution and incorporation of large functional peptide motifs, as shown by the successful incorporation of the CXCR4-binding beta hairpin CVX15 [8] and the Hdm2/X antagonist alpha helical PMI peptide [9], among others [10], into those loops.

Despite its extensive mutability, none of the aforementioned MCoTI-derived libraries used the cyclization loop as a major part of their mutated region. Display methodologies are almost universally based on expression of fusion proteins with host membrane or viral proteins – in other words, they are linear polypeptides. Therefore, the safest place to linearize and fuse MCoTI without disrupting knottin disulfide pairing is in the loop that is enzymatically cyclized post-folding – the cyclization loop. We hypothesized that mutating both the cyclization and trypsin binding loops of MCoTI would enable us to make an improved MCoTI-derived library with greater functional sequence space – so long as the stabilizing effects of cyclization could be mimicked in an alternative loop.

A central maxim of directed evolution is that you get what you screen for. This principle implies that to effectively screen disulfide-rich knottin proteins that retain ligand binding function following N-to-C cyclization as cyclotides, one requires the closure constraint be incorporated into a functionally diverse library. More recent enzyme-mediated cyclization techniques can approximate cyclization, such as by using transglutaminase to form an isopeptide bond between the side chain of glutamine and lysine residues flanking the peptide [11]. However, these techniques suffer from two limitations: (1) they require the addition of a recombinantly purified enzyme whose use scales with library size and (2) they impose terminal constraints after disulfide pairing and therefore would not prevent non-native disulfide formation in the yeast endoplasmic reticulum. The latter point is especially important, as oxidative folding experiments have shown that knottin disulfide pairing is enhanced when unfolded kalata B1 is pre-cyclized, and that beta turn nucleation in closed loops of kB1 and MCoTI leads to enhanced yields of correctly folded cyclotides [12,13].

We hypothesized that one could mimic ring closure in a linearized cyclotide by exploiting the stalk structure in the complementarity determining region 3 (CDR3) of the variable region of the heavy chain (VH) of bovine ultralong (BUL) antibodies. In many bovine ultralong VH CDR3s, the two stalk segments form a β-ribbon that constrains the termini of a disulfide-rich knob and maintains it at a position distal to the remainder of the antibody CDRs [14,15]. Importantly, the disulfide-rich knob is typically the only region of the BUL antibody that contributes to antigen binding [16–18]. We proposed to replace the disulfide-rich knob with a linearized version of the MCoTI cyclotide, using the β-ribbon stalk to physically constrain the N and C terminal residues to be in close proximity. We hypothesized that this arrangement might support the folding of a randomized MCoTI-derived library, yielding cyclotide-like binders that could be removed from the BUL scaffold and cyclized, while maintaining their binding kinetics.

We selected a BUL scFv antibody fragment into which to insert linearized MCoTI by examining BUL antibodies with crystal structures that have long, well-ordered stalks, defined as those whose ascending and descending strands form an extended β-ribbon that positions the knob far from the other CDRs of the BUL fragment. We chose the BLV1H12 BUL antibody because it has an exemplary well-ordered stalk region [14] (see Fig S1A and B). Multiple previous studies demonstrate BLV1H12’s structural tolerance to extensive modification of its stalk and knob region sequences [19]. For example, its stalk has been operationally replaced with the β-hairpin peptide sunflower trypsin inhibitor [20], and its knob has been substituted for human erythropoietin [21], bovine granulocyte colony-stimulating factor [22], and the CVX15 peptide [23].

We hypothesized that the ladder of hydrogen bonds holding the BUL stalk strands together would approximate cyclization by consistently constraining the distance between the N- and C-termini of a linearized cyclotide. We further hypothesized that this terminal constraint would enable us to linearize MCoTI in a loop that is otherwise structurally important and therefore unused as a ring-opening site in previous studies [3–6]. Finally, we hypothesized that the incorporation of library diversity into the native cyclization and trypsin binding loops of MCoTI would yield binders with a broad continuous paratope capable of binding an array of structurally distinct antigens.

## Results

### A bovine ultralong single chain variable fragment enhances the full-length display of an MCoTI-derived yeast surface display library

The ascending strands of BUL stalks are encoded by a diverse N-region at the junction of the canonical bovine ultralong IGHV1-7 and IGHD8-2 segments [24]. Given the high degree of variability possible in BUL stalks, we decided to test whether a yeast surface-displayed single chain variable fragment (scFv) derived from BLV1H12 could support a diverse set of C5-binding bovine knobs identified by MacPherson, et al [18]. On-yeast titrations demonstrated that all six knobs bound C5 with similar affinities to those published (Fig S1C). Thus, the BLV1H12-derived BUL scFv can display a structurally diverse set of disulfide-rich peptides in their binding conformations.

All previously reported MCoTI-derived libraries [3–6] linearized the cyclotide in the native cyclization loop (labelled as “L6” in Fig 1A) because native MCoTI precursors are expressed as knottins with this loop linearized prior to asparaginyl endopeptidase (AEP)-mediated cyclization [25]. These studies placed library diversity primarily in the trypsin-binding loop (“L1” in Fig 1A), and occasionally in the final two or three residues of the cyclization loop, the small three-member loop (“L3” in Fig 1A), or in the five-member β-turn loop (“L5” in Fig 1A). We sought to find a new linearization site on MCoTI so that we could mutate the cyclization and trypsin-binding loops in tandem to form a larger continuous paratope.

**Figure 1.**
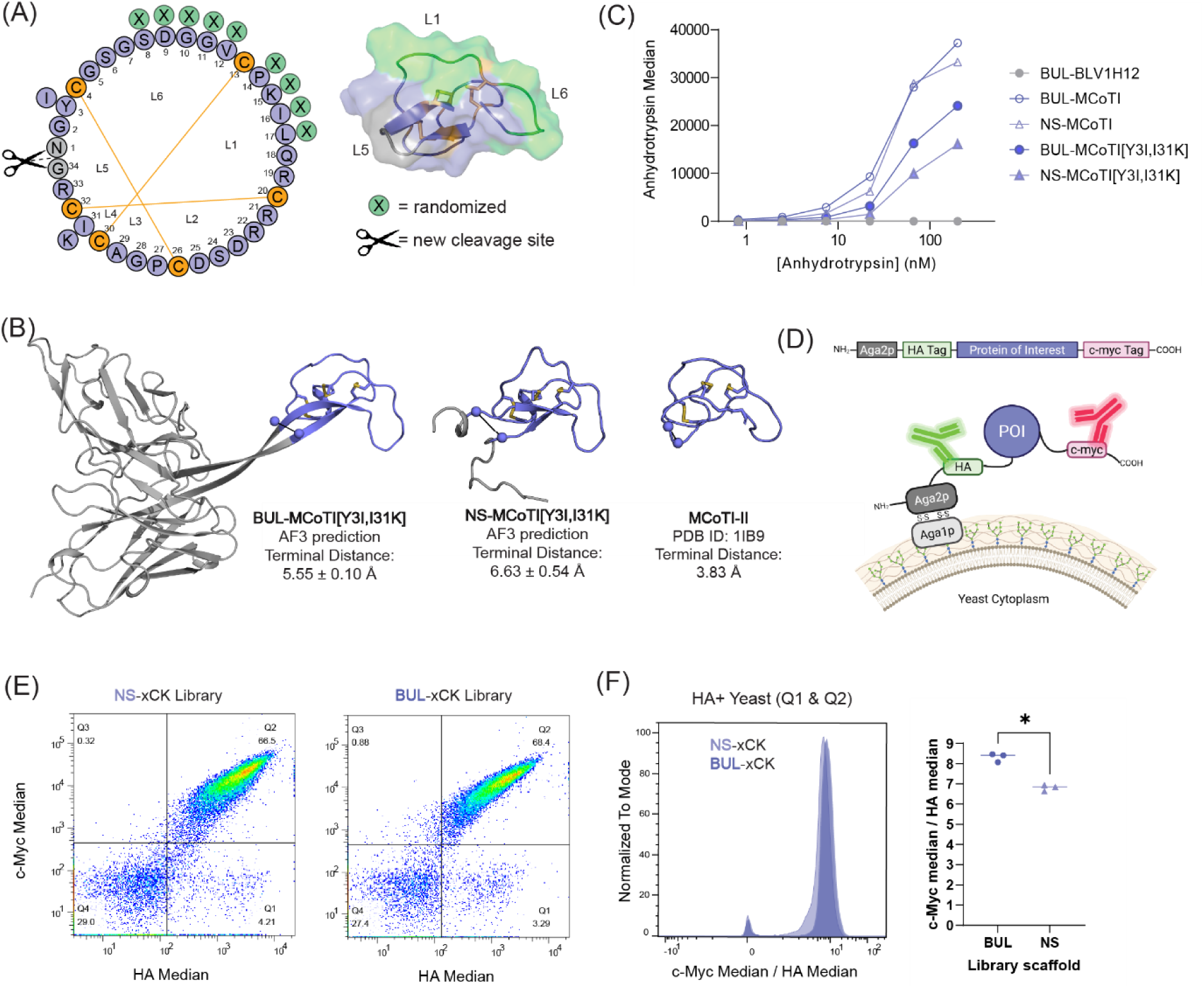
A BUL scFv supports the display of a linearized MCoTI-derived library on yeast. (A) The Cybase [28] sequence wheel for MCoTI-I, overlaid with mutations that were used for the yeast surface display libraries. Green X’s represent residues randomized to xCK, YSxCK, or NHC:1W diversity (see Fig S3 for more detail). The I in position 3 and K in position 31 are framework mutations made for cyclization and for ease of conjugation, respectively. The MCoTI cyclotide was linearized in loop 5 between N1 and G34. (B) Representative models from five AlphaFold3 predictions of BUL- and NS-MCoTI[Y3I,I31K] and the NMR structure of MCoTI-II (PDB ID: 1IB9). The α-carbon of the N-terminal Asn residue and the α-carbon of the C-terminal Gly residue are shown as blue spheres, the distance between the α-carbons is marked with a black line, and the average and standard deviation of the predicted distances are listed below the models. MCoTI residues are shown in blue, while the portions of the yeast display scaffold residues, including the BUL scFv and the NS linker, are shown in gray. (C) MCoTI and MCoTI[Y3I,I31K] were grafted into the BUL scFv or displayed unconstrained (NS) on yeast and titrated against anhydrotrypsin to assess binding as a proxy for folding. (D) A diagram of the yeast surface display construct labeled with HA and c-Myc tags. (E) HA versus c-Myc flow cytometry plots of the NS- and BUL -xCK libraries. (F) A histogram comparing the c-Myc MFI / HA MFI of the NS and BUL-xCK libraries. An analysis of full-length expression for all three library compositions in both BUL and NS. Analysis used a paired ratio t-test (geometric mean BUL/NS fold-change = 1.22, 95% CI 1.11-1.35, p = 0.0129, n = 3 paired library designs).

Given the small size of MCoTI (34 residues) and our decision to diversify large portions of L1 and L6, the linearization site options were restricted. L4 contains a single tightly constrained isoleucine residue, which we chose to mutate to lysine in order to have a single solvent-exposed NHS-ester conjugation site on the cyclotide (referred to as the I31K mutation) (Fig 1A). The constraint of a single lysine for conjugation also motivated us to select MCoTI-I for our template rather than MCoTI-II, which has an additional two lysines in a portion of the trypsin-binding loop that we did not mutate. L3 is a three-member beta turn that is close to the proposed paratope, so we decided to look elsewhere for a linearization site. That left L2 and L5 as potential linearization sites. Accordingly, we assessed the HA and c-Myc tag expression levels of yeast displaying MCoTI opened in four sites each in L2 and L5 (see Fig S2). Going forward, we refer to knottins displayed on yeast with the BUL scFv as “BUL” and knottins displayed unconstrained, with no scFv, in the traditional pCTCon2 Aga2p fusion system as “NS”. 7/8 sites displayed well in BUL, with one site (L2_+1) having no detectable c-Myc signal (Fig S2). Unconstrained L5 linearization sites had consistently higher HA and c-Myc signals than unconstrained L2 linearization sites. We chose to continue with an L5 linearization site so that we could directly compare BUL and NS under mutually well-expressed conditions.

Intending to subsequently cyclize peptides isolated from the libraries, we mutated the tyrosine residue in position 3 of linearized MCoTI to an isoleucine, referred to hereafter as the Y3I mutation (Fig 1A). This mutation was predicted to enhance AEP-mediated cyclization efficiency because AEPs cyclize most efficiently when the P2’’ position is a bulky hydrophobic residue [26]. We expected that the MCoTI framework could be compatible with this Y3I mutation, as the Craik and Suga labs were able to select for potent Factor XIIa inhibitors using the MCoTI framework that have this same tyrosine to isoleucine mutation [4].

To gain insight into how Y3I and I31K framework mutations may affect the 3D structure of the L5-linearised MCoTI, we ran five AlphaFold3 (AF3) predictions [27] with and without the BUL scFv (referred to as BUL-MCoTI[Y3I,I31K] and NS-MCoTI[Y3I,I31K], respectively. This resulted in five sets of five predicted structures per seed, per scaffold, for a total of fifty predicted structures. Regardless of terminal constraint conditions, all fifty predictions possessed native MCoTI disulfide connectivity, identical backbone root mean square deviation (RMSD) compared to the published MCoTI-II nuclear magnetic resonance (NMR) structure (BUL-MCoTI[Y3I,I31K]: 1.99±0.12 Å and NS-MCoTI[Y3I,I31K]: 1.99±0.12 Å) and high predicted local difference distance test (pLDDT) (BUL-MCoTI[Y3I,I31K]: 80 ± 7 and NS-MCoTI[Y3I,I31K]: 87 ± 6) (Fig 1B). However, BUL and NS predictions did differ in one notable metric: the distance between the alpha carbons of the N- and C-terminal residues. From the NMR structure of MCoTI-II (PDB ID: 1IB9), the asparagine and glycine residues at the apex of the L5 beta turn have a rigid peptide-bond-constrained alpha carbon distance of 3.83 Å. BUL-MCoTI[Y3I,I31K] is predicted to maintain a distance of 5.55±0.10 Å between those N- and C-terminal alpha carbons, whereas NS-MCoTI[Y3I,I31K] is predicted to have a more variable distance of 6.63±0.54 Å. Thus, neither the BUL nor NS scaffold is predicted to exactly replicate the terminal alpha carbon distance of cyclization, but the BUL scaffold is predicted to reduce the variability in that distance relative to the NS scaffold.

We expressed L5-linearized MCoTI with and without the Y3I and I31K framework mutations within the BUL and NS yeast surface display scaffolds, and assessed its ability to bind anhydrotrypsin, a deactivated form of trypsin (Fig 1C). We chose to use anhydrotrypsin, rather than trypsin, so that we could evaluate BUL versus NS binding without having to account for significant loss of signal due to trypsin cleavage of the scaffold and linkers. Nevertheless, c-Myc signals for all constructs began to drop around 200 nM anhydrotrypsin, indicating residual trypsin activity in the assay and preventing direct affinity comparison (Fig S4A). We found that BUL- and NS-MCoTI yeast bind anhydrotrypsin nearly identically, whereas BUL-MCoTI[Y3I,I31K] bound with similar dose-response and ∼65% of the maximum median fluorescent intensity (MFI) of the unmutated MCoTI constructs, and NS-MCoTI[Y3I,I31K] binds with ∼43% of the maximum MFI. The same observations hold for a trypsin titration (Fig S4C and S4D). Y3 is one of the few residues on MCoTI that is observed to form a contact with trypsin (a pi-pi stacking interaction with Y151 of trypsin) (PDB ID: 4GUX [29]), so we expected to see a slight decrease in affinity, but we did not anticipate the lower maximum MFI observed for the MCoTI[Y3I,I31K] constructs. We attributed the drop in maximum MFI for the MCoTI[Y3I,I31K] constructs to a mix of lower affinity and a lower fraction of displayed molecules adopting a trypsin-binding competent conformation as a result of the Y3I and I31K mutations. Nevertheless, we chose to retain the framework mutations because the resultant drops in maximum MFI are nearly negligible on a log-scale fluorescence activated cell sorting (FACS) plot (Fig S4B) and we expected the Y3I and I31K mutations to be important for the downstream goals of cyclization and NHS ester conjugation, respectively.

Satisfied with the expression of folded, linearized MCoTI[Y3I,I31K] on yeast, we then produced MCoTI-derived yeast surface display (YSD) libraries with both NS and BUL scaffolds. We randomized the final five residues of L6 and the first four residues of L1 to form an extended paratope anchored by a disulfide-bonded central cysteine (Fig 1A). We refer to the final five randomized residues in L6 as mutant loop 1 (ML1) and the first four randomized residues in L1 as mutant loop 2 (ML2). We chose not to mutate the first three residues of L6 (GSG) and the last two residues of L1 (QR) because we hypothesized that focusing mutational pressure on the inner mutant loop residues that face away from the BUL scFv would make for a compact paratope with less chance of interacting with the BUL scFv.

We made libraries with three different compositions, all of which were designed to exclude cysteines (to prevent unwanted disulfide rearrangement), lysines (to maintain a single lysine per construct for NHS-ester conjugation), and stop codons in the randomized regions (Fig S3A). The simplest of the three compositions was designed with equal frequency for all remaining amino acids and is referred to as xCK. The YSxCK composition is a derivative of xCK that has an overrepresentation of tyrosine and serine. Based on the binomial distribution, the overabundance of tyrosine and serine in YSxCK libraries should result in ∼60% of the library sequences having one or two serines and tyrosines each. We hypothesized that YSxCK libraries might elicit more binders because these two amino acids are abundant in human CDRs [30] and bovine ultralong VH CDR3s [15], and antibodies with CDRs composed entirely of tyrosine and serine can bind antigens with high specificity [31]. Finally, the NHC:1W library was designed to limit nonspecificity by removing arginine and tryptophan from the library composition, then dosing in one tryptophan per construct. The NHC:1W library is a pool of 9 sub-libraries that each have one tryptophan dosed in a specific position of the mutant loops, while all other mutated residues have the NHC codon (Fig S3B).

All six libraries (three compositions each in BUL and NS) were transformed into yeast with approximately 2×10^8^ transformants per library. The full-length expression of each library was assessed by HA and c-Myc labelling (Fig 1D-F). All of the libraries expressed well, with >60% of cells HA+ and c-Myc+. However, when assessing the fraction of full-length expression, defined as c-Myc median signal divided by HA median signal, it was evident that all three BUL libraries expressed a subtly, but statistically significantly higher fraction of full-length constructs than their NS counterparts (Fig 1F). Analysis using a paired ratio t-test showed a small significant difference between BUL and NS versions of each library (geometric mean BUL/NS fold change = 1.22, 95% CI 1.11-1.35, p = 0.0129, n = 3 paired library designs). This suggests that the BUL libraries are more tolerant of framework and mutant-loop diversification for full-length surface display.

### BUL constraints improve antigen binding signal from MCoTI-derived hits against multiple antigens

Initially, the xCK and YSxCK libraries were screened in their NS and BUL formats against murine CD45 (mCD45), but this first campaign yielded only nonspecific sequences that also bound the structurally unrelated antigen horseradish peroxidase (HRP). These nonspecific sequences had a high frequency of tryptophan and arginine (Fig S5), which mirrors amino acid abundances found in polyreactive antibody CDRs [32,33]. We therefore constructed the NHC:1W library in order to remove the nonspecificity caused by multi-arginine and tryptophan motifs. To enhance the chance of identifying specific binders, we screened the NS and BUL formats of this library against a modified murine tumor necrosis factor with glycine-serine linkers connecting all three monomers (mTNFx3). Binders to this trimeric antigen should benefit from avidity when displayed multivalently on yeast, improving isolation of specific binding yeast clones even for low monovalent-affinity binders. To further lower the likelihood of nonspecific binder isolation, we alternated enrichment sorts against mTNFx3 with depletion sorts against HRP.

We isolated four mTNFx3-specific hits from the BUL library, and no hits from the NS library, despite screening them under identical conditions. All four of the BUL hits had a common tryptophan-proline-proline (WPP) motif in ML2 (Fig 2A). It is possible that none of these four sequences were represented in the NS-NHC:1W library, so we transferred the hits from the BUL scaffold and displayed them in NS. None of the four sequences retained detectable binding signal to mTNFx3 in the NS scaffold (Fig 2A).

**Figure 2.**
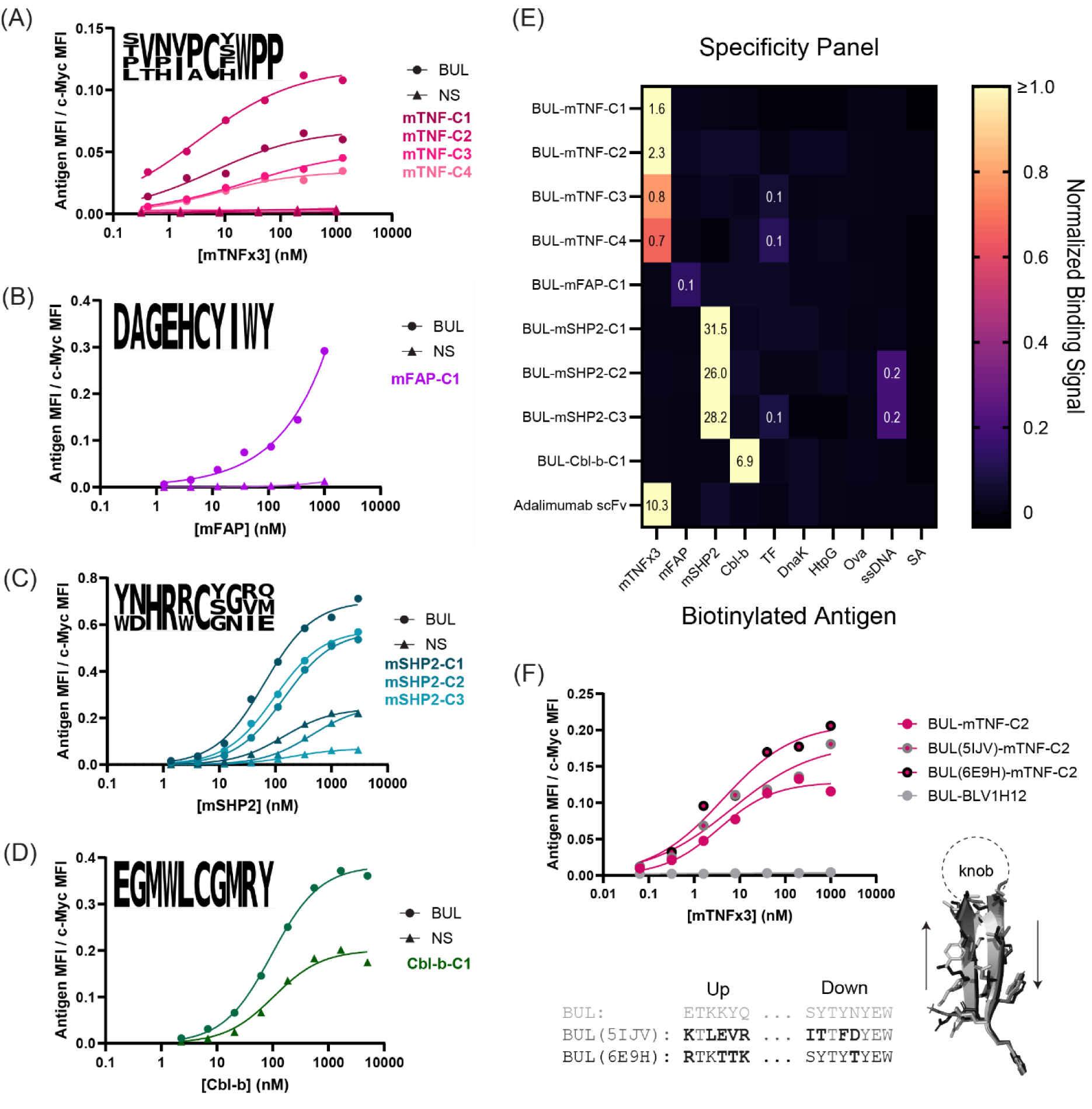
The N- and C-terminal constraints provided by the BUL scFv enhanced target-specific isolation of MCoTI-derived hits to a diverse set of antigens. (A) Each of the four knottins isolated from the BUL-NHC:1W library was placed in the BUL scaffold (filled circles) and the NS scaffold (filled triangles) and titrated against mTNFx3. The sequence logo of the five mutated residues in mutant loop 1, the four mutated residues in mutant loop 2, and the central cysteine is shown in the top left corner of the plot. (B), (C), and (D) show the titration plots for hits isolated from the BUL-Combo library, as well as those hits in the NS format against (B) mFAP, (C) mSHP2, and (D) Cbl-b. Sequence logos for the mutant loops are shown in the top left corners. (E) The BUL hits for every antigen were screened against a panel of antigens and nonspecificity reagents (mTNFx3, mFAP, mSHP2, Cbl-b, streptavidin (SA), ovalbumin (Ova), single stranded DNA (ssDNA), *E. coli* trigger factor (TF), *E. coli* chaperone protein HtpG, and *E. coli* heat shock protein DnaK to assess specificity. The antigen median signal was divided by the c-Myc median signal to normalize based on expression level. The antigen/c-Myc signal for each antigen and clone pair was normalized to the non-binding BUL-BLV1H12 clone (negative control) and a VH6 polyreactive clone (positive control) from the Kelly paper [37] so that a score of 1.0 represents equivalent binding signal to the VH6 sticky clone and a score of 0.0 represents equivalent lack of binding as the BUL-BLV1H12 clone. Note that clones typically bind their target antigen with greater antigen/c-Myc signal than the VH6 sticky clone, so specific binding interactions may have a greater score than 1.0. Scores greater than or equal to 1.0 are represented by the same color so as not to destroy the dynamic range of the plot. Cells with a score less than 0.1 are not labelled. The adalimumab scFv is included as a positive control for mTNFx3 and negative control for all other antigens. (F) The structure is an overlay of three well-ordered BUL stalks. The dashed circle at the top indicates where the BUL knob integrates with the stalk and the arrows indicate the ascending and descending strands of the stalk (PDB IDs: 5IJV, 6E9H, 4K3D). The plot to the left shows the naïve hit mTNF-C2 incorporated into all three BUL stalks and titrated against mTNFx3. The sequence alignment below the plot shows the sequences of the ascending (Up) and descending (Down) portions of each BUL stalk. Bolded residues differ from the BLV1H12 stalk.

To gauge whether these BUL libraries could be used to isolate hits against other structurally distinct antigens, we combined the BUL-xCK, BUL-YSxCK, and BUL-NHC:1W libraries into one “BUL-Combo” library with maximum diversity of around 6×10^8^ sequences and screened this library against mCD45, murine fibroblast activation protein (mFAP), murine Src homology-2-containing protein tyrosine phosphatase 2 (mSHP2), the tyrosine kinase binding domain of Cbl proto-oncogene B (Cbl-b), murine Microtubule-associated protein 1 light chain 3 beta (mLC3B), and the MATH domain of Speckle-type POZ protein (SPOP). These efforts elicited at least one antigen-specific binder for mFAP, mSHP2, and Cbl-b (Fig 2B-D); however, mCD45, mLC3B, and SPOP did not elicit any specific binders. The isolated hits were dominated by a single motif per antigen, similar to the mTNFx3 hits.

We tested each of these hits in the NS format and found that the mFAP hit bound only in the BUL format, while mSHP2 and Cbl-b hits also bound in the NS format, but at lower expression-normalized maximum MFI than when they were displayed in the BUL scaffold. We tested the specificity of each hit against the following panel of antigens: mTNFx3, mFAP, mSHP2, Cbl-b, *E. coli* prolyl isomerase chaperone trigger factor (TF), *E. coli* chaperone protein HtpG, *E. coli* heat shock protein DnaK, ovalbumin (Ova), single stranded DNA, (ssDNA), and streptavidin (SA). The chaperones [34], Ova [35], and ssDNA [36] have been reported previously as polyspecificity detection reagents. All of these isolated hits bound preferentially to the antigen they were originally screened against, though specificity varied subtly between hits with similar motifs. (Fig 2E). For example, mSHP2 hits all share the Y/W-N/D-H-R-R/W motif in ML1, yet C1 exhibits no ssDNA cross-reactivity, while C2 and C3 show weak ssDNA binding. Additionally, the two weaker mTNFx3 binders, mTNF-C3 and mTNF-C4 bound the prolyl isomerase TF just above background. All of the newly generated hits originate from the xCK or YSxCK libraries, as evidenced by the presence of arginine or glutamic acid in their mutant loop sequences, which are not encoded by NHC codons. The full-length sequences of the titrated hits are listed in Table 1. Dot plots for the nonspecificity panel and for the BUL and NS version of each clone are shown in Fig S6.

**Table 1.** Sequences of the hits isolated from the BUL-MCoTI-derived libraries. Full length sequences of the hits are grouped by target antigen. The mutant loop residues are bolded.

| Antigen | Clone | Knottin Sequence |
|---|---|---|
| Trypsin | MCoTI-I (WT) | NGYCGSGSDGGVCPKILQRCRRDSDCPGACICRG |
| mTNF | BUL-mTNF-C1 | NGICGSG**SVNIPCHWPP**QRCRRDSDCPGACKCRG |
|  | BUL-mTNF-C2 | NGICGSG**LTPIPCFWPP**QRCRRDSDCPGACKCRG |
|  | BUL-mTNF-C3 | NGICGSG**PVHVPCYWPP**QRCRRDSDCPGACKCRG |
|  | BUL-mTNF-C4 | NGICGSG**TVNVACSWPP**QRCRRDSDCPGACKCRG |
| mFAP | BUL-mFAP-C3 | NGICGSG**DAGEHCYIWY**QRCRRDSDCPGACKCRG |
| mSHP2 | BUL-mSHP2-C1 | NGICGSG**YNHRWCGNIQ**QRCRRDSDCPGACKCRG |
|  | BUL-mSHP2-C2 | NGICGSG**WDHRRCYGVM**QRCRRDSDCPGACKCRG |
|  | BUL-mSHP2-C3 | NGICGSG**YNHRRCSGRE**QRCRRDSDCPGACKCRG |
| mCbl-B | BUL-mCblB-C1 | NGICGSG**EGMWLCGMRY**QRCRRDSDCPGACKCRG |

Although the BUL scaffold improved binding signal to all four antigens, it was evidently essential for the isolation of the mTNFx3 binders. We were curious why this might be the case. First, we sought to test whether the BUL stalk was part of the mTNFx3 binding paratope. We searched the PDB for replacement BUL stalks that have similar main chain structures to the BLV1H12 stalk but distinctly different side chains (see Fig 2F). The stalks from PDB entries 5IJV and 6E9H met these criteria, and we constructed new BUL scFvs to display mTNF-C2, the mTNFx3 hit with the highest binding signal. We also tested whether the native BUL-BLV1H12 scFv bound mTNFx3. We found that altering the amino acid diversity of the BUL stalks made no difference to mTNF-C2’s ability to bind mTNFx3 and that BUL-BLV1H12 was incapable of binding mTNFx3. Thus, the data suggest that the BUL terminal constraints promoted the correct presentation of the paratope for binding.

### BUL terminal constraints shift the conformational equilibrium of an mTNF-binding knottin toward a binding-competent state

It was surprising that the mTNFx3 hits – despite likely receiving a large signal benefit from avidly binding to their trivalent antigen – had no detectable signal in the NS format. We knew that BUL terminal constraints were needed to enable binding, but we did not know whether the hits were assuming the desired knottin fold. We suspected that a round of affinity maturation might stabilize the mTNFx3 binding conformation of one of these hits, yielding an improved clone for which we could determine the NMR structure. We performed a round of error prone PCR (epPCR) affinity maturation on all four naïve mTNFx3 hits to create a new pooled YSD library. We continued to use the BUL constraints in this affinity maturation campaign because they were essential for the success of the naïve library.

Four sorts using decreasing concentrations of mTNFx3 led to the continual enrichment of clones with improved binding signal (Fig S7A). As we conducted the epPCR sorts, we sequenced a handful of clones per sort to assess how the libraries were evolving. Unmutated wildtype naïve binders made up the bulk of sort 1, BUL-mTNF-C2[S6F] was the first mutant enriched in sort 2, BUL-mTNF-C3[S6F] enriched in sort 3, and BUL-mTNF-C3[S6F,V9A] (hereafter referred to as BUL-mTNF-v2-C1) dominated sort 4 (Fig S7B). This final clone had high antigen-binding MFI and superior avid affinity compared to the naïve clones, despite being derived from one of the weaker mTNF naïve hits, mTNF-C3 (Fig 3A). We tested this affinity matured clone in the NS scaffold and found that, unlike the naïve mTNF hits, it maintained nearly identical binding signal to its BUL counterpart (Fig 3B).

**Figure 3.**
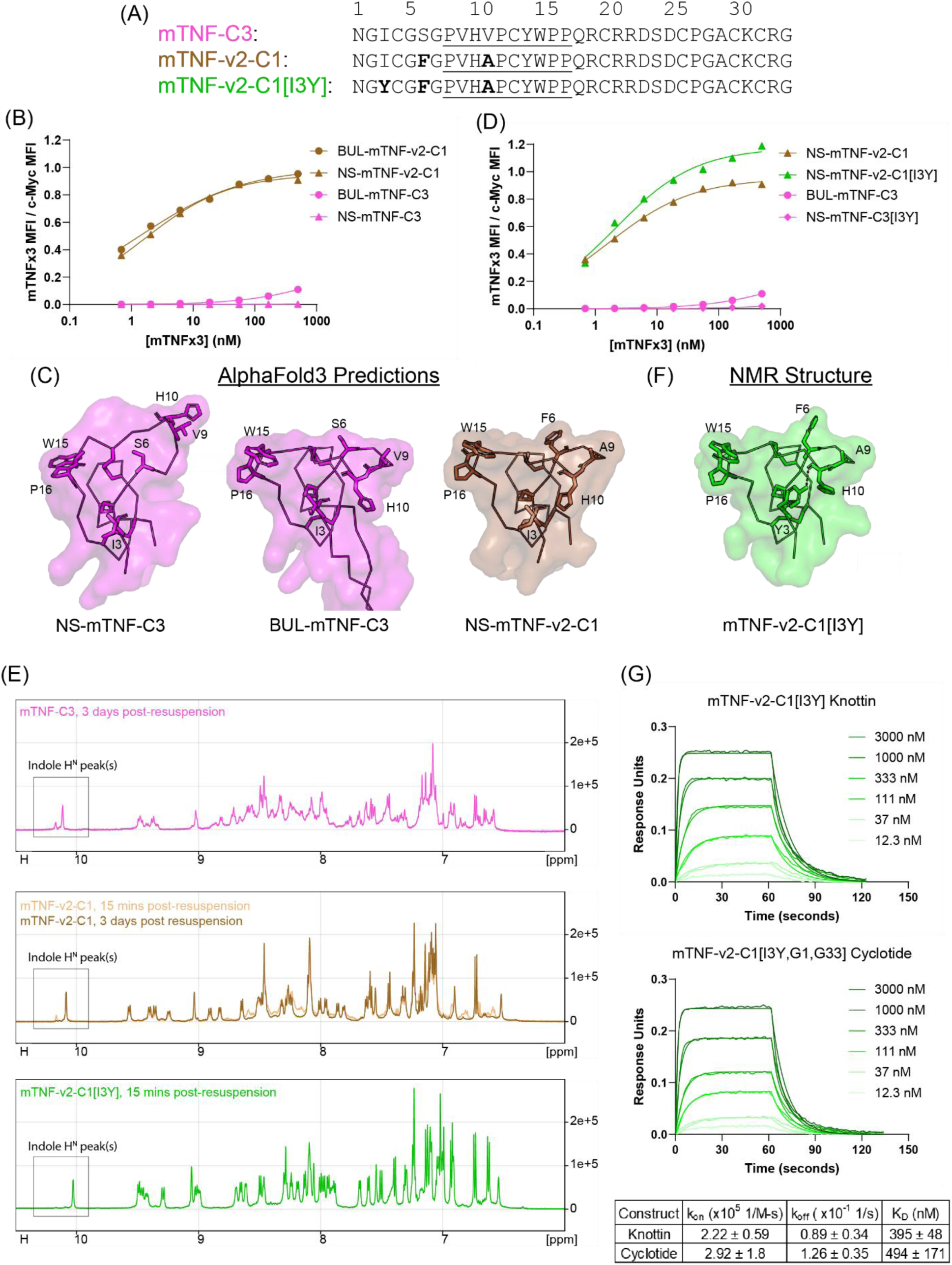
Affinity maturation mutations in a murine TNF hit independently reproduce the effects of BUL constraints and lock the paratope into a flat binding conformation characterized by a cis prolyl peptide bond. (A) Sequence alignment of naïve hit mTNF-C3, epPCR-derived binder mTNF-v2-C1, and rationally improved binder mTNF-v2-C1[I3Y]. Mutant loops are underlined and epPCR mutations and rational mutations are bolded. (B) A titration plot of the BUL (circles) and NS (triangles) versions of naïve clone mTNF-C3 (pink) and its epPCR-derived daughter clone mTNF-v2-C1 (brown). (C) AlphaFold3 predictions of the NS-mTNF-C3 (left, pink), BUL-mTNF-C3 (center, pink) and NS-mTNF-v2-C1 (right, brown) knottin structures are shown. Key residues are labeled and shown as sticks, including disulfides (unlabeled). (D) NS-mTNF-C3[I3Y] (pink diamonds) and NS-mTNF-v2-C1[I3Y] (green triangles) with rationally introduced I3Y mutation were displayed on yeast and titrated against mTNFx3. (E) 1D NMR spectra for *E. coli*-produced knottins mTNF-C3 (top, pink), mTNF-v2-C1 (middle, light and dark brown), and mTNF-v2-C1[I3Y] (bottom, green) after either 15 minutes or 3 days post-resuspension in 90% H2O + 10% D2O. The HN peak(s) from the indole on the W15 are framed in a black box. (F) The NMR solution structure for the mTNF-v2-C1[I3Y] knottin with key residues shown as sticks. The hydrogen bond between Y3 and H10 is shown as a red dashed line. (G) mTNFx3 binding ability of mTNF-v2-C1[I3Y] knottin (top) and mTNF-v2-C1[I3Y,G1,G33] cyclotide (bottom) were assessed via biolayer interferometry. The average and standard deviation of the k_on_, k_off_, and K_D_ (n=3 BLI runs) are tabulated below the plots.

Structural predictions with AlphaFold3 (AF3) were used to generate mechanistic hypotheses that could elucidate why BUL-mTNF-C3 and NS-mTNF-v2-C1 could bind mTNFx3, but NS-mTNF-C3 could not. We ran 10 seeds each for NS-mTNF-C3, BUL-mTNF-C3, and NS-mTNF-v2-C1 (Fig 3C). This process yielded 50 predictions each with high average pLDDT for the NS clones (NS-mTNF-C3: 92 ± 4 and NS-mTNF-v2-C1: 93 ± 4). Notably, we also ran 10 seeds of BUL-mTNF-C3 and 8 of the seeds (40 predictions) were low confidence with less than 70 pLDDT in the knottin region, despite having high confidence for the rest of the BUL scFv. Unlike the NS clone predictions, which all had native MCoTI disulfide connectivity, these 40 low confidence predictions had unpaired cysteines or disulfide pairings that matched those of the BLV1H12 knob. We predicted structures of the other naïve mTNF binders – BUL-mTNF-C1, BUL-mTNF-C2, and BUL-mTNF-C4 – in order to probe whether this was a BUL-mTNF-C3-specific prediction artifact or if it was reproducible across multiple BUL predictions. The fraction of high-confidence seeds broadly tracked with the maximum antigen-binding signal of the naïve binders, ranging from 1/10 high-confidence seeds for BUL-mTNF-C4 to 10/10 for BUL-mTNF-C2 (Fig S8). Despite originating from independently isolated binders, all high-confidence BUL predictions converged on a common knottin architecture (backbone RMSD = 0.46 ± 0.40 Å across 18 seeds [90 predicted structures] aligned to the highest pLDDT prediction of the set; Fig S8). The strong similarity between the high confidence predictions of each of the BUL naïve binders suggested that these predictions captured a reproducible structural solution across multiple independently isolated hits. Because AF3 was trained on PDB-derived structural data, we cannot exclude the possibility that prior exposure to related BUL and knottin structures influenced these predictions. Acknowledging that caveat, we nevertheless decided to use the 10 high confidence BUL-mTNF-C3 models as a source of structural hypotheses for subsequent experimental testing.

Relative to the MCoTI-II NMR structure, the NS-mTNF-C3 prediction set remained closer to the parental scaffold than either BUL-mTNF-C3 or NS-mTNF-v2-C1 prediction sets (backbone RMSDs compared to MCoTI-II: 2.55 ± 0.42 Å, 3.84 ± 0.06 Å, and 4.05 ± 0.12 Å, respectively). Notably, the backbone RMSD of BUL-mTNF-C3 was considerably lower with respect to NS-mTNF-v2-C1 than to NS-mTNF-C3 (1.40 ± 0.07 Å and 4.09 ± 0.36 Å, respectively), suggesting that BUL constraints and affinity maturation independently favor a common conformation (Fig 3C).

Upon closer inspection of representative predictions for each construct (Fig 3C), the binders BUL-mTNF-C3 and NS-mTNF-v2-C1 have a shared predicted paratope shape that differs significantly from the nonbinder NS-mTNF-C3 prediction and the MCoTI-II NMR structure. Generally, the binder prediction sets have flat paratopes, perpendicular to the BUL stalk, whereas the NS-mTNF-C3 prediction has a vertically oriented paratope, parallel with the stalk. The entire mutant loop of NS-mTNF-C3 was predicted to reach out into the solvent with H10 above S6, while in the binder predictions, the side chain of H10 was oriented downward toward the main chain of the C-terminal portion of L5, resulting in a flat ML1 conformation. Surprisingly, in ML2, the two binder predictions consistently adopt a cis peptidyl-proline bond between W15 and P16, whereas NS-mTNF-C3 adopts a trans peptidyl-proline bond within the conserved W-P motif. This distinction was observed across all predictions in each set.

Neither of the affinity maturation mutations (S6F nor V9A) was predicted to form any new, directly stabilizing interactions with the WPP motif – or any other residue for that matter. Instead, we hypothesized that the bulky side chain of F6 sterically hinders the upward movement of ML1. Additionally, its solvent-exposed orientation suggested that it could form new favorable interactions with mTNFx3 – an idea which is further elaborated upon in the next section. From the epPCR sequencing data (Fig S7), we see that the S6F mutation led to enrichment for both mTNF-C2 and mTNF-C3 hits – further evidence that these hits have a similar binding mode. The role of the V9A mutation was harder to predict given the inherent uncertainty of the AF3 predictions and the lack of predicted side chain contacts.

Before moving to NMR structure assessment of the affinity matured knottin, we consulted the literature to assess how we could rationally improve the mTNFx3 binder. The nucleation of folding for the structurally similar knottin EETI-II has been described previously and likely bears on interpretation of our results [38]. It is suggested that F26 of that peptide initiates non-native interactions with distal residues to nucleate folding and proper disulfide pairing. This assertion is supported by the observation that randomizing the residues in loop 5 of EETI-II led to the enrichment of tyrosine in the final position of that loop [39], and by the strong conservation of F/Y in that position across the trypsin inhibitor knottin family [40]. Loop 5 of EETI-II is homologous to our designated L5 of MCoTI, and residue 26 of EETI-II correlates with our residue 3 of L5-linearized MCoTI, which we mutated from tyrosine to isoleucine (Y3I) to enhance cyclization efficiency (Fig 1A). Accordingly, we tested mTNF-v2-C1 with the I3Y reversion mutation to see if this would enhance mTNFx3 binding signal. NS-mTNF-v2-C1[I3Y] showed clear signal enhancement over NS-mTNF-v2-C1 while maintaining a similar dose-response (Fig 3D). NS-mTNF-C3[I3Y] did not gain appreciable binding signal even at 500 nM mTNFx3.

We assessed the accuracy of the AF3 predictions by producing mTNF-C3, mTNF-v2-C1, and mTNF-v2-C1[I3Y] knottins and analyzing their structures by NMR spectroscopy (Fig 3E). We obtained 1D-^1^H NMR spectra immediately upon loading the peptide samples (approximately 15 minutes after resuspension), as well as three days after resuspension to check the time dependency of the peaks. Starting with mTNF-C3 three days post-resuspension, we observed that there were two far downfield peaks representing the single HN of the indole ring of the W15 side chain. Furthermore, peak broadening in the fingerprint region (7.5 – 9.0 ppm) indicated structural heterogeneity occurring across mTNF-C3. However, resonances were generally well dispersed indicative of a correctly folded molecule and arguing against a random coil state. The NMR spectra for mTNF-v2-C1 15 minutes after suspension also displayed two indole HN peaks, as well as a broadened fingerprint region. The indole HN doublet resolved to one peak by 3 days post-resuspension, and the fingerprint region resolved into sharper peaks. Finally, mTNF-v2-C1[I3Y] had a single indole HN peak from 15 minutes post-resuspension, as well as a sharper fingerprint region. Notably, the single I3Y mutation led to a slight shift in almost every amide proton peak.

The 1D-^1^H NMR results suggested that mTNF-C3 remained in a slowly exchanging conformational equilibrium, while mTNF-v2-C1 annealed into a dominant conformation over time. The mTNF-v2-C1[I3Y] conformation was highly stable for both time points, so either it equilibrated to the single conformation more rapidly and within the time it took to load the sample into the NMR magnet, or it was always locked in one conformational state. Given the prominence of the WPP motif in the mTNFx3 binders (Fig 2A), the large conformational paratope differences predicted by AF3 for nonbinder versus binders (Fig 3C), and the disappearance of any residual binding signal for the prolyl isomerase TF to NS-mTNF-v2-C1[I3Y] (Fig S9), we interpreted these results as suggesting that both BUL constraints and affinity maturation led to a shift in conformational equilibrium towards a flat paratope with a stabilized *cis* W-P peptide bond in ML2. Importantly, our data suggest that this conformational change represents a significant change in the entire paratope that is observable on the NMR timescale as a result of the slow W-P peptide bond isomerization, rather than an effect driven solely by localized proline isomerization in a flexible region of the peptide, which should reach equilibrium in minutes.

We conducted 2D NMR for each of these peptides to assess the conformation of the W15-P16 peptidyl-proline bond. The spectra for mTNF-C3 never resolved into one stable state, so we were unable to accurately assign those peaks. We were able to assign peaks for mTNF-v2-C1 and mTNF-v2-C1[I3Y] and found that both of the affinity matured peptides had a cis W15-P16 peptide bond, evidenced by a strong nuclear Overhauser effect (NOE) between the alpha hydrogens of W15 and P16 (Fig S10). We solved the structure for mTNF-v2-C1[I3Y] (Fig 3F) and found that the AF3 prediction set for NS-mTNF-v2-C1 was similar to the NMR solution set, differing by a backbone RMSD of 1.70 ± 0.23 Å. The NMR structure set itself had low variability across the 20 solutions (backbone RMSD of 0.68 ± 0.21 Å), and each solution in the set confirmed that the flat, hydrophobic paratope of mTNF-v2-C1[I3Y] had a cis Trp-Pro peptide bond in ML2 that solvent exposed the side chain of W15, and that ML1 formed a flat β-turn with H10 pointing down towards the loop 5 main chain. Furthermore, the structures revealed an unexpected hydrogen bond between the hydroxyl hydrogen of Y3 and the main chain carbonyl oxygen of H10, which appeared to further anchor ML1 in its flat confirmation. The average Y3 HH to H10 O distance was 2.80 ± 0.66 Å across all structures and the bond was present in 14 of the 20 structures.

We tested the mTNF-v2-C1[I3Y] knottin, as well as a backbone cyclized version of it (mTNF-v2-C1[I3Y,G1,G33]) using biolayer interferometry (BLI). Two additional glycines in L5 were necessary to efficiently cyclize it with [C247A]OaAEP1_b_ [41,42] (Fig S11). We found that both the knottin and the cyclotide bind mTNFx3 with similar affinity and kinetics: K_D_: 395 ± 48 nM, k_on_: 2.22 ± 0.59 x10^5^ M^-1^ s^-1^, k_off_: 0.89 ± 0.34 x10^-1^ s^-1^ for the knottin versus 494 ± 171 nM K_D_, 2.92 ± 1.80 x10^5^ M^-1^ s^-1^ k_on_, and 1.26 ± 0.35 x10^-1^ s^-1^ k_off_ for the cyclotide (Fig 3G). These results suggest that the stable, flat paratope represented consistently in the NMR structure is the binding conformation and that a BUL-isolated binder can be converted to a cyclotide without disrupting binding.

### The affinity-matured mTNF-binding knottin targets a receptor-competitive epitope

Finally, we assessed whether the affinity matured knottin binds a functional epitope on mTNFx3. To find the epitope, we produced an epPCR library encoding mutants of mTNF monomers on yeast and screened it against a BUL antibody version of the mTNF-v2-C1 binder (BUL-IgG) (Fig S12). We used the bivalent BUL-IgG construct so that we could maintain avidity effects for better dynamic range while sorting. We conducted three consecutive sorts of the population of mTNF mutant clones that did not bind BUL-IgG until the library had a single clean negative population. Finally, we sorted this nonbinder mTNF mutant population against mTNFR1-monoFc and selected for mTNF mutants that still bound mTNFR1 (Fig S12B). This final mTNFR1+ sort helped to exclude mTNF mutant clones that had stop codons, global misfolding, and mutations that prevented trimerization at the potential expense of excluding mTNF mutants that ablate both mTNFR1 and BUL-IgG binding. We sequenced the sorted library using Illumina Next Generation Sequencing (NGS) and isolated any single mutants that had more than 50 reads in the NGS dataset. We tested these single mutants of mTNF on yeast against mTNFR1-monoFc and BUL-IgG and confirmed that they bind mTNFR1 but do not bind BUL-IgG (Fig S12C). When mapped onto mTNF, the mutations that ablate BUL-IgG binding cluster around the interface of mTNF monomers (Fig 4A and B).

**Figure 4.**
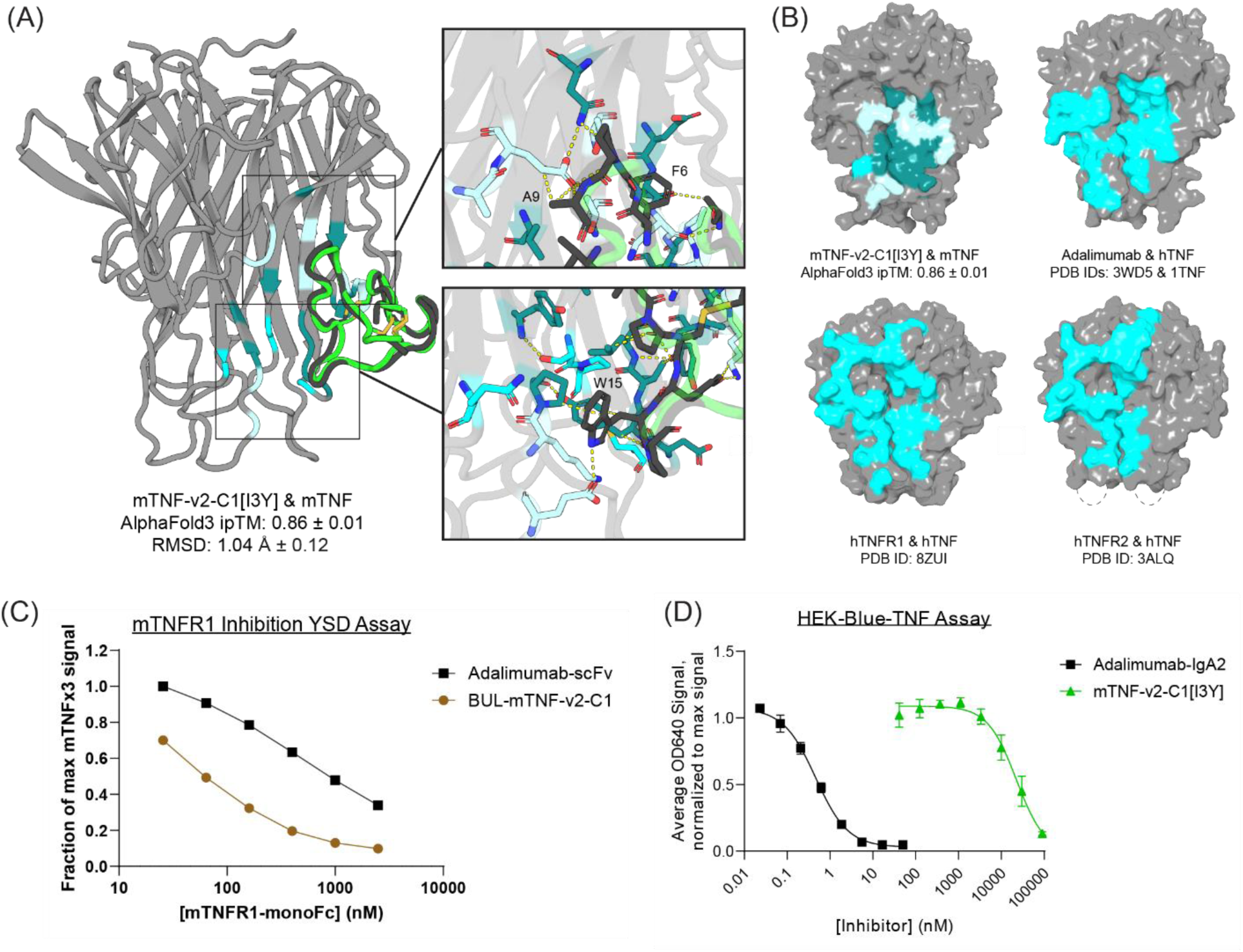
The affinity-matured mTNF-binder targets a receptor-competitive epitope. (A) The AF3 prediction of mTNF-v2-C1[I3Y] (black) binding to mTNF (grey) overlaid with the NMR solution structure of mTNF-v2-C1[I3Y] (green). Epitope mapped residues that are within 4.5 Å of the AF3 predicted binding site are colored dark teal; epitope mapped residues that are more than 4.5 Å from the AF3 predicted binding site are colored cyan, and residues that are within 4.5 Å of the AF3 predicted binding site, but not in the epitope mapping dataset are colored light cyan. Highlighted panels show the predicted binding interactions of ML1 (top) and ML2 (bottom) of mTNF-v2-C1[I3Y] with mTNF. Predicted epitope residues are shown as sticks, as are contacting paratope residues. Predicted contacts within 3.5 Å are shown as yellow dashed lines. A6 and F9 are labelled in the top panel and W15 is labelled in the bottom panel. (B) The epitopes of various binders to mTNF and hTNF are mapped in cyan on grey TNF molecules (rotated 45° to the left compared to (A)). Residues in the mTNF-v2-C1[I3Y] and mTNF AF3 prediction are colored as described in (A). (C) BUL-mTNF-v2-C1 yeast were incubated with mTNFx3 and increasing concentrations of mTNFR1-monoFc. Brown represents the mTNFx3 binding signal of BUL-mTNF-v2-C1 yeast, while black squares represent the mTNFx3 binding signal of adalimumab-scFv yeast. Signals are normalized to the maximum mTNFx3 signal. (D) Results from three biological replicates of the InvivoGen HEK-Blue-TNF *in vitro* inhibition assay. Adalimumab is represented by black squares and mTNF-v2-C1[I3Y] is represented by green triangles.

To get a better sense of how the knottin might bind mTNF, we ran five AF3 seeds of the complex of mTNF-v2-C1[I3Y] with mTNF, for a total of 25 predicted complexes. The predicted complexes had high average global interface predicted template modeling score (iPTM) of 0.86 ± 0.01, an average interface predicted aligned error (PAE) of 3.32 ± 0.14 Å, and an average interface pLDDT of 85 ± 1. 42 of 46 unique residue-residue contacts identified at the interface were conserved in at least 80% of predictions, demonstrating strong convergence on a common binding mode. Contact residues are identified as any residues containing heavy atoms within 4.5 Å of the knottin-TNF interface. Finally, we selected a representative complex prediction and aligned the NMR ensemble for mTNF-v2-C1[I3Y] to the complex. We found that the NMR ensemble has an average backbone RMSD of 1.04 ± 0.12 Å compared to the knottin predicted in the complex (Fig 4A).

Key predicted contacts are summarized in Table S1 and shown in Fig 4A. Consistent with its solvent-exposed prominence in the NMR structure, W15 is predicted to make multiple interface contacts with mTNF: its main chain hydrogen bonds with the main chain of Y72 on chain 1 of mTNF, its side chain forms a weak pi-pi stack with the side chain of Y72, and it forms van der Waals interactions with the side chains of E109, K111, and P112 on chain 2 of mTNF. The residues changed in affinity maturation, F6 and A9, are also predicted to make several contacts: the side chain of F6 is predicted to form van der Waals interactions with T76 and N136 on chain 1 of mTNF and the main chain of A9 is predicted to hydrogen bond with and have van der Waals interactions with the side chain of E145 on chain 2 of mTNF. 12 of the 21 residues on mTNF that are predicted to have contacts with mTNF-v2-C1[I3Y] were identified in the epitope mapping dataset (D71, Y72, V73, L74, N91, V96, P112, Y114, V135, L137, and Y140) with greater than 50 NGS reads. Another three predicted contacts (T76, E145, and K111) are in the NGS single mutant dataset, but only had 47, 22, and 25 reads, respectively. The remaining six residues that are predicted to be within 4.5 Å of the knottin, but that are not in the epitope mapping dataset (T78, E109, N136, P138, K139, and A144) may be important for mTNFR1 binding, or they may not be contacted by the knottin. Four epitope-mapped residues are not within the 4.5 Å interface threshold; they may provide important second shell stabilization interactions with the epitope.

We compared the contacts of hTNFR1, hTNFR2, and adalimumab on hTNF from published crystal structures with the predicted and epitope mapped contacts of the AF3 mTNF:mTNF-v2-C1[I3Y] complex and found a high degree of overlap (Fig 4B). To test this, BUL-mTNF-v2-C1 yeast were incubated with mTNFx3, then titrated with increasing concentrations of mTNFR1-monoFc. This simple competition assay resulted in a dose-dependent decrease in mTNFx3 signal with increasing concentrations of mTNFR1-monoFc, indicating that BUL-mTNF-v2-C1 competes with mTNFR1-monoFc (Fig 4C). Finally, we tested the ability of the mTNF-v2-C1[I3Y] knottin to inhibit mTNFx3 signaling on InvivoGen HEK-Blue-TNF cells (Fig 4D). Under the tested conditions, the knottin inhibits 50% of mTNFx3 signaling through cell-displayed hTNFR1 and hTNFR2 at a concentration of ∼23 µM (95% CI, 14 to 63 µM, n=3). The high IC50 relative to the 400-500 nM affinity of mTNF-v2-C1[I3Y] likely reflects the high occupancy needed to inhibit the highly avid interaction of mTNFx3 with cell-surface bound hTNFR1/2.

Overall, the strong overlap of the epitope mapping results with the AF3 predicted complex site, the low backbone RMSD between the NMR solution structure and the predicted complexed knottin, and the inhibitory effect of mTNF-v2-C1[I3Y] in the HEK-Blue-TNF assay further supports the hypothesis that the NMR structure’s flat paratope with a cis W-P peptide bond represents the binding conformation of the knottin – the same binding conformation that BUL constraints biased mTNF-C3 towards.

## Discussion

Our initial hypothesis was that the BUL constraints would mimic cyclization in any loop. Were this true, all L2 and L5 linearization sites would have displayed well in BUL, including L2_+1. L5 linearization sites were strongly favored in NS, implying that the extended β-turn in L5 is inherently more resilient to cleavage than the short helical turn in L2. Importantly, we have shown that an affinity matured knottin isolated with BUL constraints can be produced as a cyclotide without altering its binding kinetics (Fig 3G) – though two glycine residues had to be added to enhance AEP cyclization efficiency (Fig S8). Although we focused on incorporating MCoTI-I into the BUL scFv, we believe that other cyclotides could be incorporated using the same linearization site permutation methods, especially in loops stabilized by beta turns. Previous studies have shown that nucleating the L5 beta turn in EETI-II, MCoTI-II, and kB1 led to improved yield during oxidative folding [13,38]. We suspect that the BUL stalk effectively mimicked nucleation of the L5 beta turn, which could explain subtly enhanced the ratio of full-length expression in the BUL-Combo library compared to the NS-Combo library (Fig 1F).

Within the BUL-Combo library, we attempted three different sequence randomization designs: NHC:1W, xCK, and YSxCK. Although all seven antigens were screened against the BUL-NHC:1W library, only mTNFx3 elicited hits from this library. We designed the NHC:1W library to limit nonspecific binding, but we simultaneously implemented routine depletion of nonspecific clones by conducting negative sorts against polyspecificity detection reagents. The depletions were sufficient to remove nonspecific sequences from the libraries, leading to successful isolation of hits derived from xCK and YSxCK. A factor that may have contributed to the lack of binders for mLC3B and SPOP is that these antigens are smaller (15 kDa and 21 kDa, respectively) than mTNFx3, mFAP, mSHP2, and Cbl-B (53, 170, 68, and 45 kDa, respectively). mCD45 is a moderately sized antigen (45 kDa), but it is highly glycosylated. Thus, the ability to bind an antigen with the BUL-Combo library may correlate with its accessible surface area. Following this logic, the short loops of the BUL-Combo library may restrict its structural diversity and limit its ability to generate compatible binders to antigens with small accessible surface areas. We suspect that larger BUL-MCoTI-derived libraries with unrestricted amino acid diversity in the mutant loops and a range of loop lengths will result in a greater breadth of antigen binding, as long as they are routinely pruned of nonspecific binders with depletion sorts against polyspecificity detection reagents.

The BUL scFv enhanced hit isolation to mTNFx3 with the NHC:1W library, compared to the NS scaffold. Furthermore, those isolated hits did not bind when transferred to the NS scaffold (Fig 2A). All the other hits isolated from the BUL-Combo library showed an antigen binding signal drop when displayed unconstrained in the NS scaffold (Fig 2B-D). The BUL constraints appeared important for isolating weak hits to multimeric antigens like mTNFx3 and mFAP, but not as important for isolating stronger hits to monomers like mSHP2 and Cbl-b. BUL constraints subtly enhanced the full-length expression of the libraries compared to NS (Fig 1F); however, this ∼20% increase in the ratio of full-length expression describes libraries in aggregate and was driven by a small fraction of NS clones with poor c-Myc expression. The subtle increase in full length expression from BUL constraints does not explain the major binding differences in BUL vs NS hits for mTNFx3 and mFAP, which had high c-Myc expression in both scaffolds (Fig S6B). The stalk swap experiments on mTNF-C2 argued against the idea that the BUL stalk itself was making contacts with mTNFx3 (Fig 2F). This set of results led us to hypothesize that the BUL constraints led to a significantly higher fraction of constructs adopting a binding conformation on the yeast surface – effectively increasing the density of weak binders to a point that they can capture their antigens with avid interactions.

We cannot definitively distinguish whether BUL constraints primarily increased the fraction of correctly folded knottins, shifted the conformational equilibrium of correctly folded knottins toward a binding-competent state, or contributed to both processes, but several observations favor a substantial contribution from conformational selection. Affinity maturation generated a variant that retained high-affinity binding in the absence of BUL constraints (Fig 3B); AF3 predictions converged on a common binding-competent conformation for the BUL-naïve and NS-affinity-matured binders (Fig 3C and Fig S8); NMR confirmed key features of that conformation in affinity matured clones, including a cis W15-P16 peptide bond, a flat paratope architecture, and knottin disulfide connectivity (Fig 3F and Fig S10); epitope mapping aligned well with a high confidence AF3 complex prediction, which again matched the NMR paratope conformation (Fig 4A); and inhibition assays confirmed experimentally that the affinity-matured knottin’s paratope is competitive with TNF receptors (Fig 4D). These results are consistent with BUL terminal constraints enriching a binding-competent conformational state in mTNF-C3 that enabled its selection from the naïve library.

Several experimental results surprised us throughout this analysis. First, the prominent cis peptidyl-proline bond in the binding conformation of the mTNFx3 binders was unexpected, as most peptide bonds occur in the trans conformation. However, Trp-Pro peptide bonds exhibit a substantially higher population of the cis isomer [43]. Furthermore, the canonical cyclotide kalata B1 contains a cis Trp-Pro peptide bond in loop 5, and the entire Möbius cyclotide subfamily is defined by the presence of a cis peptidyl-proline bond in this loop [1]. Second, we did not anticipate a nearly three orders of magnitude drop in apparent affinity when moving from the avid yeast surface display format to the non-avid BLI experiment. We hypothesize that affinity maturation primarily improved the on-rate by shifting the paratope conformation towards the binding state. In this model, the more preorganized affinity-matured knottins could then use their faster on-rate to trap mTNFx3 by binding it in three sites, frequently falling on and off, but rarely losing contact with all three sites at once.

In retrospect, the Y3I framework mutation to enhance AEP-mediated cyclization was not necessary because our eventual cyclization strategy [41] did not rely on a bulky P2’’ residue. In fact, the I3Y reversion mutation had a positive effect on mTNF-v2-C1 binding. An aromatic in the Y3 position may enhance knottin nucleation [38], yet NS-mTNF-v2-C1 binds mTNFx3 well without the reversion mutation (Fig 3B), suggesting that it does not require Y3 to fold into a knottin. Furthermore, NS-mTNF-C3[I3Y] still could not bind mTNFx3 appreciably, so Y3 was not sufficient to restore binding via the hypothesized knottin nucleation enhancement. Unlike in the mTNF-v2-C1[I3Y] NMR structure (Fig 3F), Y3 does not form hydrogen bond interactions with the cyclization loop in MCoTI. Instead, it seems that the I3Y mutation in mTNF-v2-C1[I3Y] led to a serendipitous stabilization of ML1 in a way that is specific to this binder’s paratope. We did not individually assess the effect of the I31K framework mutation on folding or binding, but the amelioratory effect of the I3Y reversion mutation supports limiting framework mutations in future BUL-MCoTI libraries or at least allowing those mutated sites to access a range of amino acid diversity, including the wildtype amino acid. Conversely, we recommend extending the freely mutated region of the libraries to include all of L1 and L6, as the vastly improved mTNF-v2-C1 would theoretically have been accessible to such a library.

Although several other publications have detailed successful binder isolation using MCoTI-derived libraries [3–6], this is the first paper to linearize the knottin in L5 and constrain the termini of the cyclotide with BUL stalk in order to extensively diversify an intact cyclization and trypsin-binding loops. This is also, to our knowledge, the first paper to show that a single MCoTI-derived library can be used to isolate specific binders against multiple structurally distinct antigens, including TNF – which has been a challenging target even for advanced *de novo* design models to generate binders to [44–47]. In the mTNFx3 case study, the BUL scaffold enhanced binding and hit isolation, and the binders’ paratopes consisted of diversified portions of the former cyclization and trypsin-binding loops. Structural analyses are consistent with the BUL constraints favoring a binding-competent conformation, though whether this mechanism applies to other targets remains unknown. Such terminal constraints may also disfavor some binding conformations, but by limiting terminal separation they could favor knottin-like structures and preserve access to cyclotide-compatible conformations. More broadly, these results demonstrate that structural constraints derived from bovine ultralong antibodies can be used to expand the explorable mutational space of cyclotide-based display libraries while preserving access to cyclotide-compatible binding conformations.

## Materials and Methods

### Cloning and Yeast Transformation

Most yeast surface display methods used in this section are detailed in depth in the Kang protocol [48]. The following is a brief description of our cloning, yeast transformation strategy, and induction methods which serve as a general example for all single clones that we generated using the pCTCon2 backbone.

The BUL BLV1H12 scFv was ordered as a gBlock from IDT. pCTCon2 was digested with BamHI-HF and NheI-HF restriction enzymes from NEB (Cat # R3136S and R3131S) and purified via agarose gel extraction using the NucleoSpin Gel and PCR Clean-up kit from Takara Bio (Cat # 740609). The BUL-BLV1H12 gBlock was In-Fusion (Takara Bio, Cat # 638943) cloned with the digested and purified backbone, then the In-Fusion reaction was transformed into Stellar *E. coli* cells (Takara Bio, Cat # 636766) and plated on LB carbenicillin selection plates. Individual colonies were sent for Sanger sequencing using Quintara Bio’s colony sequencing service and their GAL1 and T7 primers. One of the confirmed colonies was miniprepped using the Epoch GenCatch Plasmid Miniprep kit (Cat # 2160250). The plasmid DNA was transformed into chemically competent RJY100 yeast using the Zymo Frozen-EZ Yeast Transformation II Kit (Cat # T2001). The transformed yeast were plated on SD-CAA plates and incubated at 30°C for two days to select plasmid bearing clones. A single yeast colony was selected from the plate and grown in 2 mL of SD-CAA at 30°C overnight. 2×10^7^ cells were taken from the saturated SD-CAA culture, pelleted at 1000xg for 1 minute in a centrifuge and resuspended in 2 mL of fresh SD-CAA (for an OD600/mL of 1.0, corresponding to a cell density of 1 x10^7^ cell/m). This culture was grown at 30°C, 250 rpm for 4 hours until it was in growth phase (2.0-5.0 OD600/mL). At this stage, 2 x10^7^ cells were pelleted and resuspended in 2 mL of SG-CAA induction media, to be induced overnight at 20°C, 250 rpm. SD-CAA plates with yeast colonies were kept in parafilm at 4°C to be used as a source of transformed yeast for several months, as were SD-CAA cultures. For easier cloning into the BUL-scFv construct, we made a BsaI cassette plasmid (BUL-BsaI-Cassette) that uses BsaI restriction enzyme sites to flank the BLV1H12 knob and scarlessly remove it. We ordered the C5-binding knobs and cyclotide DNA from IDT and cloned them, transformed them, and induced them as described above.

### Protein Preparation

Human C5 protein was purchased from Complement Technology Inc (Cat# A120) and randomly biotinylated using ThermoFisher EZ-Link Sulfo-NHS-Biotin (Cat # A39256). Trypsin, Type IX-S from porcine pancreas (Cat# T0303-1G) was ordered from Sigma-Aldrich and made into anhydrotrypsin using phenylmethylsulfonyl fluoride by following the protocol detailed in this source [49]. Ovalbumin was purchased from Sigma-Aldrich (Cat# A5503) and stored lyophilized at 4°C. The same biotinylation reagents were used for all randomly biotinylated proteins mentioned (C5, trypsin, anhydrotrypsin, mCD45-R0, mTNFx3, and Ova). Biotinylated HRP came from the Pierce Biotin Quantitation Kit (ThermoFisher Cat# 28005). A random 28 bp sequence of biotinylated ssDNA was ordered from IDT as a polyspecificity detection reagent (5’- /5Biosg/GGCGCCTGACGGATTTAAGGGGCCCACA -3). mFAP-Avitag was purchased from Acro Biosystems (Cat # FAP-M82Q8) and was used for the titration and specificity panel.

mCD45-R0, mTNFx3, monoFc-mFAP, BUL-IgG, and mTNFR1-monoFc were produced using Freestyle 293-F cells (ThermoFisher, Cat # R79007). All except for BUL-IgG have C-terminal H6 tags. BUL-IgG was designed to have the same VH as the BUL-mTNF-v2-C1 scFv, as well as the native bovine CH1. We combined this VH-CH1 fragment with the human IgG1 (hinge, CH2, and CH3) gene in the BUL-IgG plasmid. We also prepared the BUL-LC plasmid, which is universal for all BUL antibodies. All of the proteins made in Freestyle 293-F cells have the gWiz backbone with the Kozak sequence followed by the human light chain leader sequence. For each protein, we used PEI to transfect 300 mL of FreeStyle 293-F cells with a 200 µg of plasmid DNA (or 100 µg each of BUL-LC and BUL-IgG plasmids), allowing them to produce protein at 37°C for one week prior to harvesting. Supernatants for each protein were harvested, sterile filtered with 0.2 um filters, and adjusted to pH 7.4 with 10x PBS. Each His-tagged protein was purified using TALON resin (Takara Bio, Cat # 635502) and desalted into PBS (Corning, Cat# 21-040-CV) using repeated spins with Amicon filters (Millipore, Cat# UFC901008). BUL-IgG was purified with rProtein A Sepharose Fast Flow antibody purification resin (Cytiva, Cat# 17127903).

mSHP2, Cbl-b, mLC3B, SPOP, TF, DnaK, and HtpG proteins were produced as H6-SUMO-SpyTag003-*Antigen*-AviTag fusions in BirA-transformed competent E. coli cells (BPS Bioscience Cat# 27462). E. coli was cultured at 37°C in 1 L of LB with 50 µg/mL kanamycin and 50 µg/mL streptomycin. Each liter of BirA *E. coli* was induced at an OD600/mL ∼0.6 with 0.4 mL of 1 mM IPTG and 1 mL of 40 mg/mL biotin in DMSO. The induced *E. coli* were incubated overnight at 20°C and pelleted the next morning. The cell pellets were washed in 40 mL PBS, resuspended in 40 mL PBS with 10 mM imidazole and an EDTA-free protease inhibitor tablet (ThermoFisher, Cat # A32955), and sonicated on ice three times for 60s at 50% duty and output intensity set to 5 with the Branson Sonifier 250. The sonicated cell lysate was centrifuged at 10000xg for 30 mins, then sterile filtered. The clarified lysate was added to columns with 1 mL of pre-equilibrated HisPur Ni-NTA resin (ThermoFisher Cat# 88221), washed with 10 mL of 20 mM imidazole in PBS, eluted with 15 mL 150 mM imidazole in PBS, concentrated in Amicon columns, and desalted in PBS using PD10 columns (Cytiva Cat# 17085101). All of these proteins were biotinylated by the BirA enzyme in the *E. coli*.

All proteins were flash frozen in small aliquots using liquid nitrogen and stored at -80°C. Individual aliquots were thawed when needed, stored at 4°C for less than one week, and discarded after that time. All recombinantly produced antigens were checked on a 4-12% Bis-Tris gel (ThermoFisher Cat# NP0323BOX) to ensure that they had a major band at the expected molecular weight.

### Library Production

Phosphoramidite trimers for the xCK and YSxCK libraries were ordered from Ella Biotech. For the construction of the NHC:1W library, ssDNA oligos were ordered from IDT. 10 oligos were ordered for the NHC:1W libraries. 9 of the 10 oligos had NHC codons in all positions of the mutant loops, except for one position (different in each oligo) with a TGG codon for Trp. The remaining oligo had no Trp codon and only NHC codons. The zero Trp oligo was added to represent 57% of the NHC:1W pool and the remaining one Trp oligos were added to each represent 4.8% of the pool. The trimers and oligos had constant regions flanking the diversified mutant loops that were used as sites for an initial PCR amplification with Q5 polymerase (NEB, Cat # M0492S) using the amp_1_forward (CGCGACGTATTATTGCACAACAGTGCACCAGGAAACAAAAAAGTATCAGAACGGTATCTGCGGTTCTGGT) and amp_1_reverse primers (CATAATTGTACGTGTATGAGCCTCTACATTTACAAGCACCTGGACAATCAGAATCACGACGGCAACGCTG). The resulting 170 bp PCR product was purified on a 2% TAE agarose gel using the NucleoSpin Gel and PCR Clean-up kit. We then amplified the inserts to 299 bp long with Taq PCR using the same conditions as listed in the Kang protocol [48], but with the amp_2_forward (CATTACAAAGGACAATTCTAAAAGCCAGGTGTCCCTGAGCGTCAGCAGTGTGACAACCGAGGATAGCGCGACGTATTATTGCACAACAGT) and amp_2_reverse primers (TTTGTTCGGATCCAGAAGAAACGGTTACCAACAGGCCCTGCCCCCATACATCCACGTACCATTCATAATTGTACGTGTATGAGCCTCTAC). The BUL-BsaI-Cassette pCTCon2 backbone was digested with BsaI-HF-v2 (NEB, Cat # R3733S) in the same manner as described in the Kang protocol [48]. 4 µg of 299 bp insert DNA, 1ug of pre-digested backbone DNA, and no other alterations to the protocol, we were able to reliably achieve around 4 x10^7^ transformants per electroporation. Five electroporations per library yielded ∼2 x10^8^ transformants per library.

For the epPCR library, we used 30 cycles of epPCR with 2 uM 8-oxo-2’-deoxyguanosine-5’-triphosphate (8-oxo-dGTP) (TriLink Biotechnologies, Cat # N-2034), 2 uM 2’-deoxy-p-nucleoside-5’-triphosphate (dPTP) (TriLink Biotechnologies, Cat # N-2037), 2.5 U Taq DNA polymerase with ThermoPol Reaction Buffer (NEB, Cat # M0267S), and 20 ng of template plasmid DNA. The epPCR reaction used epPCR_forward (AGTGCACCAGGAAACAAAAAAGTATCAG) and epPCR_reverse (CCACGTACCATTCATAATTGTACGTGTATGA) primers. We gel extracted the 161 bp insert, then prepared it with a Taq PCR amplification for electroporation, in the same manner as described in the Kang protocol [48], using epPCR_amp_forward (CATTACAAAGGACAATTCTAAAAGCCAGGTGTCCCTGAGCGTCAGCAGTGTGACAACCGAGGATAGCGCGACGTATTATTGCACAACAGTGCACCAGGAAACAAAAAAGTATCAG) and epPCR_amp_reverse (TTTGTTCGGATCCAGAAGAAACGGTTACCAACAGGCCCTGCCCCCATACATCCACGTACCATTCATAATTGTACGTGTATGA). Four individual electroporations – one per parent clone – yielded approximately 1.6 x10^8^ transformants in the epPCR library.

The mTNF epitope mapping library was made similarly to the above epPCR library. The mTNF monomer was amplified from the mTNFx3 mammalian expression plasmid, with added pCTCon2 overhangs, and In-Fusion cloned into pCTCon2. The pCTCon2-mTNF plasmid was epPCR’ed using 10 cycles of Taq PCR with 2 uM 8-oxo-dGTP and 2 uM dPTP using mTNF_epPCR_forward (CTTCGCAGTTCTTCACAAAATTCATCCG) and mTNF_epPCR_reverse (CAGAGCAATTACTCCGAAATAAACTTGGC). The 468 bp product was gel extracted, then amplified using Taq PCR with mTNF_amp_forward (GAGGCGGTAGCGGAGGCGGAGGGTCGGCTAGCCTTCGCAGTTCTTCACAAAATTCATCCG) and mTNF_amp_reverse (CCTCTTCAGAAATAAGCTTTTGTTCGGATCCCAGAGCAATTACTCCGAAATAAACTTGGC). 4 µg of the amplified insert was electroporated with 1 µg of NheI-HF and BamHI-HF digested pCTCon2 backbone for one electroporation.

### Flow Cytometry Preparation

For HA and c-Myc expression experiments, 1×10^5^ induced yeast were pelleted in a 96-well V-bottom plate. The cells were washed with 200 µL of PBS + 0.1% BSA (PBSA) and pelleted at 3000xg for 2 minutes. The plate was decanted and resuspended in 100 µL of a 1:1000 dilution of chicken IgY anti-c-Myc-epitope antibody (Cat# ACMYC, Exalpha) and mouse IgG anti-HA clone 16B12 (Biolegend, Cat # 901501) and incubated at room temperature for 20 minutes at 180 rpm. The plate was spun down and washed twice with 200 µL of PBSA, then cells were resuspended in 1:1000 dilution of goat anti-mouse-IgG AlexaFluor-647 (GaM-647) (Cat# A-21235, ThermoFisher) and goat anti-chicken-IgY AlexaFluor-488 (GaC-488) (Cat# A-11039, ThermoFisher). These cells were wrapped in aluminum foil and incubated at room temperature for 20 minutes at 180 rpm. The plate was spun down and washed twice with 200 µL of PBSA, then resuspended in 100 µL PBSA and run on the BD Symphony A1 flow cytometer.

For antigen titrations, induced yeast were washed in 1 mL 0.1% PBSA, pelleted at 3000xg for 2 minutes, aspirated, and resuspended to be at a concentration of 4000 cells/uL. 10 µL of washed cells were added to each well of 96-well v-bottom plate, then 40 µL of 1.25x antigen solution was added to each well. The cells and antigen solution incubated overnight at 4°C, shaking at 180 rpm. Plates were spun down at 3000xg for 2 minutes, decanted, and washed 2x on ice with 200 µL of ice cold PBSA. After the wash, 100 µL of ice-cold primary stain was added to the cells and they incubated at 4°C for 20 mins at 180 rpm. The primary stain consisted of 1:1000 dilution of chicken anti-c-Myc-epitope antibody and 1:1000 streptavidin AlexaFluor-647 (SA-647) (Cat# S21374, ThermoFisher). The wash steps were repeated, and secondary stain was added to the cells under the same incubation conditions. The secondary stain consisted of only 1:1000 dilution of GaC-488 in PBSA.

For the nonspecificity panel, all of the same conditions were used as for the antigen titrations, except for the following differences: All wells had 1×10^5^ cells, and all antigens were incubated with the cells a 1 uM for 30 minutes at 4°C. The specificity scores were calculated by the following method: The median antigen binding signal was divided by the median c-Myc signal to normalize binding by expression level. The antigen/c-Myc signal for each antigen and clone pair was normalized to the non-binding BUL-BLV1H12 clone (minimum signal) and the VH6 sticky clone from the Kelly paper [37] (maximum signal) so that a score of 1.0 represents equivalent binding signal to the VH6 sticky clone and a score of 0.0 represents equivalent lack of binding as the BUL-BLV1H12 clone.

The mTNFR1-monoFc inhibition assay was conducted similarly to the titrations described above, except for the following differences. 40 µL of 250 nM biotinylated mTNFx3 was added 10 µL of cells for 200 nM final concentration. This mix was incubated for 15 mins at RT, 180 rpm. 40 µL of mTNFR1-monoFc was added to the mix at varying concentrations, ranging from 1111 nM to 11 nM final concentration. The mix was allowed to incubate and compete at RT for 30 mins, shaking at 180 rpm. The cells were washed and stained with primaries and secondaries, as described above.

### Bead and FACS Sorts

Bead sorts largely followed the Kang protocol [48], except that they used 10x the prescribed amount of beads, or 1 bead per 50 yeast. All volumes were scaled according to yeast diversity, besides this increase in bead volume. The increase in bead volume was accompanied by a scaled increase in biotinylated antigen moles per bead. The initial mCD45 sort against xCK/YSxCK libraries was only depleted against bare streptavidin beads. The mTNFx3 sorts against NHC:1W libraries were depleted with both SA beads and HRP-coated SA beads prior to positive bead selections. In the remainder of the antigen campaigns, negative bead sorts were conducted against streptavidin beads, TF-coated SA beads, HtpG-coated SA beads, and DnaK-coated SA beads in 0.1% PBSA. The positive bead sorts against mFAP, mSHP2, Cbl-b, mCD45, mLC3B, and SPOP-coated beads were conducted in PBS + 1% w/v BSA and 5 uM Ova without biotinylation. mFAP bead sorts also had 1% mouse serum to prevent unwanted Fc binders from enriching. Positive bead sorts were repeated until the libraries were less than 1×10^6^ max diversity, at which point we moved to FACS.

For FACS, cells were incubated with 1 uM antigen for at least 30 minutes at room temperature on the rotor – with the exception of Cbl-b, which was incubated at 4°C due to antigen instability – before being washed twice with 1mL cold PBSA on ice. They were stained with primaries and secondaries as mentioned in the “Flow Cytometry Preparation” section, but with 200 µL of staining solution instead of 100 µL. Cells were sorted into tubes containing 2 mL of SD-CAA, then incubated at 30°C, 250 rpm until they reached saturation. Once hit enrichment was evident, we used the Zymoprep Yeast Plasmid Miniprep II kit to isolate DNA from each library. Miniprepped DNA was transformed into *E. coli* and plated on LB carbenicillin plates. Approximately 20 single colonies were Sanger sequenced per library to assess the clones with the highest enrichment.

The epPCR library was sorted identically to the naïve libraries, except that decreasing concentrations of mTNFx3 were used for FACS (see Fig S7).

The epitope mapping library was FACS sorted against BUL-IgG three times, collecting the nonbinding population each time. This triply enriched population was sorted against mTNFR1-monoFc once and the high antigen binding population was enriched. This BUL-IgG-negative, mTNFR1-monoFc-positive population was sequenced with Illumina NGS.

### Computational Structure Analysis

The amino acid sequences of BUL-MCoTI[Y3I,I31K], NS-MCoTI[Y3I,I31K], NS-mTNF-C3, BUL-mTNF-C1, BUL-mTNF-C2, BUL-mTNF-C3, BUL-mTNF-C4, and NS-mTNF-v2-C1 were submitted to the AlphaFold3 server on multiple random seeds using default settings (five seeds for BUL-MCoTI[Y3I,I31K] and NS-MCoTI[Y3I,I31K] and 10 seeds for all other sequences). Each seed produced five predicted structures. The pLDDT average and standard deviation was calculated across the set of predictions for each sequence. Average backbone RMSDs (including N, Ca, O, and C) and their standard deviations were calculated across the entirety of the NS sequences (residues 1-34), and only across the knottin portion of the BUL constructs (residues 237-270 in the BUL-scFv).

The complex of mTNF-v2-C1[I3Y] and three trimmed mTNF monomers was also predicted in AlphaFold3. The mTNF monomers were not connected by a glycine linker, and their disordered N-terminal tails (residues L1 to N7) were trimmed to increase the confidence of the prediction. Five seeds were run of this four-part complex, yielding 25 predictions. The average and standard deviations of the following metrics were calculated across the prediction set: the global iPTM, the interface PAE, and the interface pLDDT. Additionally, the number of contacts (< 4.5 Å distance) that are conserved in 80% of the structures was also calculated.

### Knottin and Cyclotide Production

The knottins and cyclotide precursors were produced as H6-SUMO fusions in a pE backbone. The plasmids were transformed into SHuffle T7 Express *E. coli* (NEB, Cat# C3029J), seeded into 1 L of LB kanamycin, grown to OD600/mL of 0.6, and induced with 0.4 mL of 1 mM IPTG. The induced cultures incubated overnight at 20°C and were purified in the same way as the *E. coli*-produced proteins in the “Protein Preparation” section. The H6-SUMO tag was cleaved with SUMO protease, and the cleavage product was prepared for reverse phase high pressure liquid chromatography (RP-HPLC) with 0.1% trifluoroacetic acid (TFA) and 10% acetonitrile (ACN). The entirety of the cleaved product was loaded onto a Zorbax 300-SB C18 9.4×250mm, 5 um column (Agilent, Cat # 880995-202) and separated on a 10-60% buffer B gradient, where buffer A is 0.05% TFA in H2O and buffer B is 0.05% TFA in 90% ACN. The isolated peak was analyzed with MALDI-MS with α-Cyano-4-hydroxycinnamic acid (Sigma-Aldrich, Cat # 47687) to confirm the exact molecular weight, then lyophilized in a Labconco 4.5 L FreeZone -84°C freeze dryer overnight.

Following the Smithies paper [41], we produced three different cyclotide precursors: mTNF-v2-C1_GL, mTNF-v2-C1[I3Y]_GL, and mTNF-v2-C1[I3Y,G1,G33]_GL. The “GL” peptide motif is recognized at the peptide’s C-terminus by AEPs and is cleaved off in the process of cyclization. This motif is preceded by an Asn, which forms a peptide bond with the N-terminal residue of the peptide. The mTNF-v2-C1[I3Y,G1,G33]_GL precursor has two extra glycines in loop 5 that increase its flexibility and its accessibility for cyclization. Following the cyclization protocol from Yap, et al [42]. and using activated [C247A]OaAEP1_b_ AEP provided by the Craik Lab, we tested the cyclization of each of these three cyclotide precursors at 50 µM in pH 6.0 buffer with 200 nM, 500 nM, or 1000 nM AEP (see Fig S11). The unreacted cyclotide precursors, cleaved precursors, and cyclotides were isolated using the aforementioned RP-HPLC conditions, and their masses were confirmed by MALDI-MS.

### NMR Spectroscopy

Knottins were produced in *E. coli*, as described above. mTNF-C3, mTNF-v2-C1, and mTNF-v2-C1[I3Y] were dissolved in 90% H_2_O,10% D_2_O. 1D-^1^H, 2D TOCSY, 2D NOESY, ^15^N HSQC, and ^13^C HSQC NMR spectra were acquired on a Bruker AVANCE III 600 MHz spectrometer equipped with a cryogenically cooled probe at 298K. Variable temperature 1D ^1^H NMR and 2D TOCSY spectra were acquired at 283, 288, 293, 303, and 308 K to determine amide proton temperature coefficients. To identify slowly exchanging amide protons, the mTNF-v2-C1 and mTNF-v2-C1[I3Y] knottins were lyophilized and resuspended in 100% D_2_O, and a series of 1D ¹H and 2D TOCSY spectra was recorded. Spectra were processed with Bruker Topspin software. For mTNF-v2-C1[I3Y] the 2D TOCSY, NOESY, and ^15^N HSQC recorded in H_2_O/D_2_O at 298 K and the ^13^C HSQC in D_2_O at 298 K were assigned with CCPNMR 2.5.2 software [50] and the sequential assignment protocol [51]. NOE cross-peaks from the 2D NOESY spectra are used as distance restraints to calculate the 3D structure.

### Biolayer Interferometry & TNF Signaling Assays

The Octet R8 was used to run BLI experiments. We prepared a large stock of mTNFx3-Avitag in BLI buffer (1% PBSA + 0.05% Tween20, pH 7.4) and determined via a loading experiment that 2 µg/mL mTNFx3-Avitag was optimal. A plate was prepared with the first column filled with 200 µL of BLI buffer blanks, the second column wells filled with 200 µL of 2 µg/mL mTNFx3-Avitag (except for a blank in B7), and the third column filled with 200 µL of knottin or cyclotide in 3-fold dilutions ranging from 3000 nM to 12.3 nM. C7 was filled with 3000 nM knottin/cyclotide, and C8 was left as a blank. Streptavidin biosensor tips (Sartorius Cat#18-5019) were incubated in BLI buffer at 37°C for 10 min before the run began. The sample plate also incubated at 37°C for 10 min before the run. All of the following steps ran at 37°C and 400 rpm. The sensors transferred to column 1 for one minute to set the baseline, transferred to column 2 for 80 seconds to load ligand, and transferred back to column 1 for 60 seconds to set a new baseline. Then, the sensors transferred to column 3 to assess knottin on association for 60 seconds, followed by a final 60 second dissociation step in column 1. Data were analyzed using the Octet Analysis software.

HEK-Blue-TNF cells were purchased from InvivoGen (Cat# hkb-tnfdmyd). We thawed them upon receipt into DMEM (ATCC, Cat# 30-2002) with 10% HI-FBS (Gibco, Cat# A5256801) and no antibiotics. We repassaged once more without antibiotics, and then once with normocin, puromycin, and zeocin, as recommended by InvivoGen. We froze down 1 mL aliquots of 3.7×10^6^ cell/mL in DMEM + 20% HI-FBS + 10% DMSO. We made sure that they had been passaged in selective antibiotics at least twice, then passaged without antibiotics once before using cells for the HEK-Blue assay. We purchased adalimumab-IgA2 (InvivoGen, Cat# htnfa-mab7) as a control for the assay. The HEK-Blue-TNF assay was prepared as recommended by InvivoGen. We serially diluted adalimumab-IgA2 or mTNF-v2-C1[I3Y] knottin in PBS, then added 15 µL of inhibitor and 5 µL of mTNFx3 to each well for preincubation at 37°C for 30 minutes. The final concentration of mTNFx3 in the wells was 10 pM. We split the cells into antibiotic-free media two days prior to the assay. We prepared the cells for the assay by removing their media, washing briefly with 37°C PBS, incubating in 37°C PBS for two minutes to lift off the cells, then spinning down the cells at 150 xg for 5 mins at RT and resuspending them in 37°C DMEM + 10% HI-FBS (no antibiotics) at a concentration of 0.28×10^6^ cell/mL. Thus, we aliquoted approximately 5×10^4^ cells per well. We incubated these cells overnight at 37°C and used the Quanti-Blue assay to readout SEAP production.

## Acknowledgements

This work was supported by access to the facilities of the Australian Research Council Centre of Excellence for Innovations in Peptide and Protein Science (CE200100012). D. J. C. is a National Health & Medical Research Council (Australia) Leadership Fellow (2009564).

Lauren Duhamel and Anthony Tabet kindly provided purified mCD45 and mTNFx3 to screen the libraries against, as well as encouragement for the project. Heather Amoroso and Riley Abrashoff from the Mass Spectrometry & Biopolymers: Biopolymers & Proteomics core at the Robert A. Swanson (1969) Biotechnology Center in the Koch Institute enabled the HPLC purification and MALDI-MS of the mTNFx3 binding knottins. Michele Griffin, Michael Tramontanis, Ella Skinner-Sloan, and Glenn Paradis of the Flow Cytometry core at the Swanson Biotechnology Center maintained the sorters and flow cytometers used in this paper.

O. T. P. was a recipient of the National Science Foundation Graduate Research Fellowship from 2022 to 2025. This work was partly funded by the MIT-Northpond Program.

## Supplemental Figures

**Figure S1:**
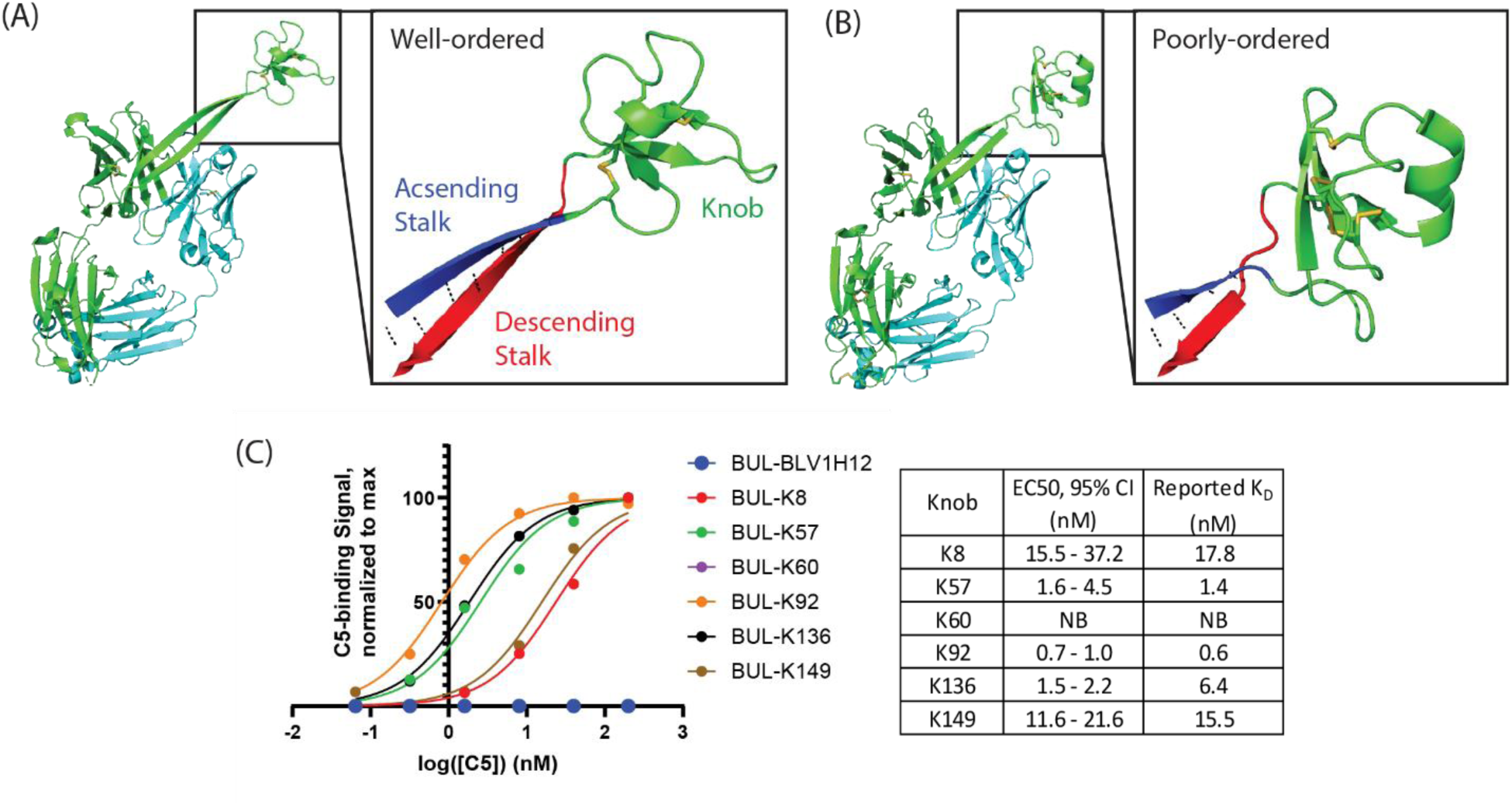
Background information for the construction of the BUL scFv. (A) An example of a well-ordered stalk on a bovine ultralong antigen binding fragment (Fab) (BLV1H12, PDB ID: 4K3D). The light chain is colored cyan, the heavy chain is colored green, and disulfide bonds are shown as yellow sticks. The boxed area contains the stalk and knob region, and the zoomed in portion shows that region in more detail, with the ascending stalk colored blue and the descending stalk colored red. Main chain hydrogen bonds between the stalk strands are shown as black dashed lines. (B) An example of a poorly ordered stalk on a BUL Fab (A01, PDB: 5ILT). (C) A diverse set of C5-binding bovine knobs were grafted into the BUL-BLV1H12-derived scFv and titrated against C5. The table to the right reports their yeast displayed EC50s compared to their published affinities [18].

**Figure S2:**
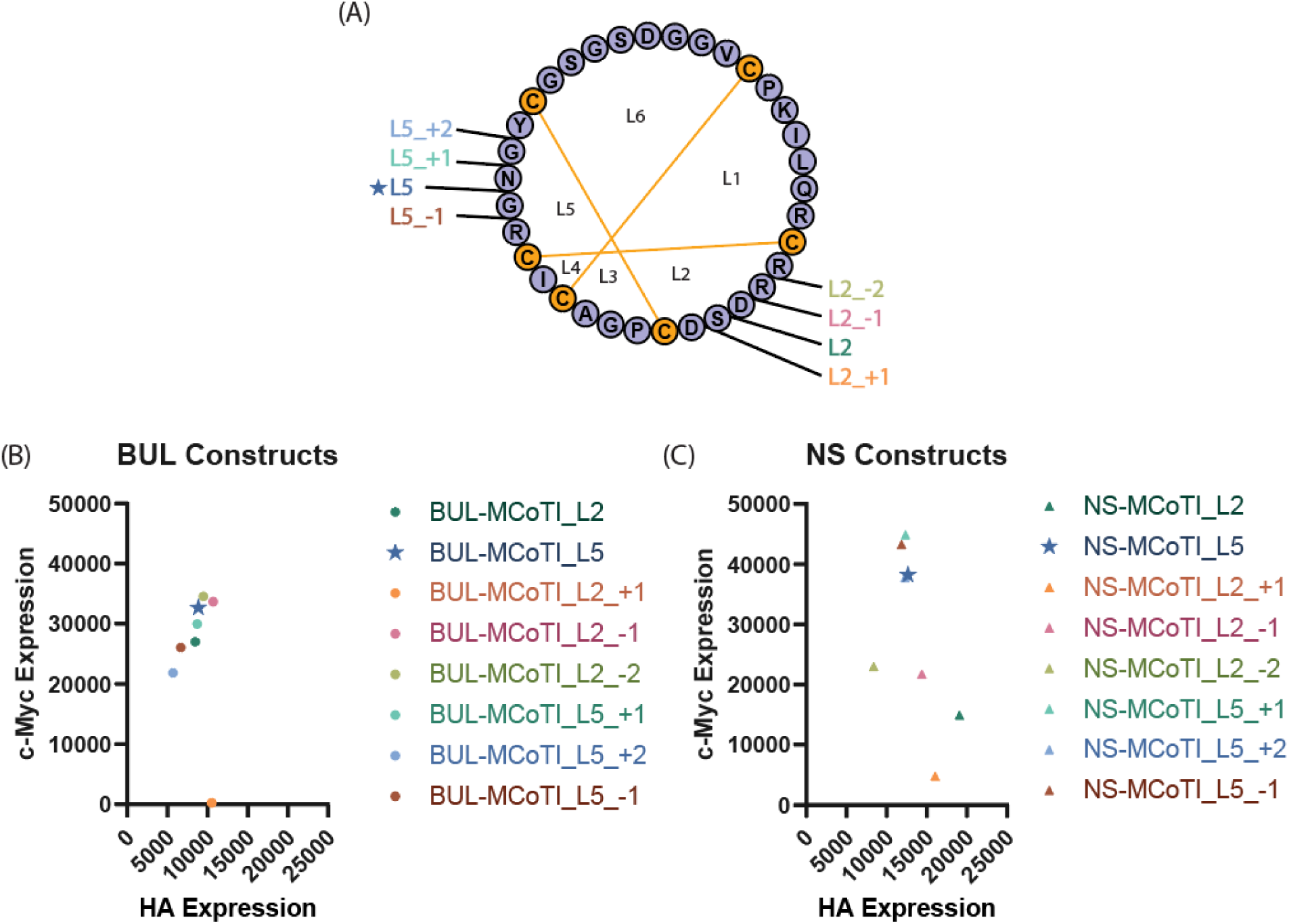
Selecting a linearization site on MCoTI-I. (A) A schematic of the locations of the eight linearization sites tested in MCoTI-I: four in loop 2 and four in loop 5. The six cysteines and their disulfide bonds are highlighted in yellow. The sequence wheel was created using Cybase [28]. (B) All eight linearized MCoTI-I variants were placed into the BUL scFv or (C) were left unconstrained (referred to as no scFv and abbreviated as NS) on yeast. Median expression signal for c-Myc and HA tags are plotted.

**Figure S3.**
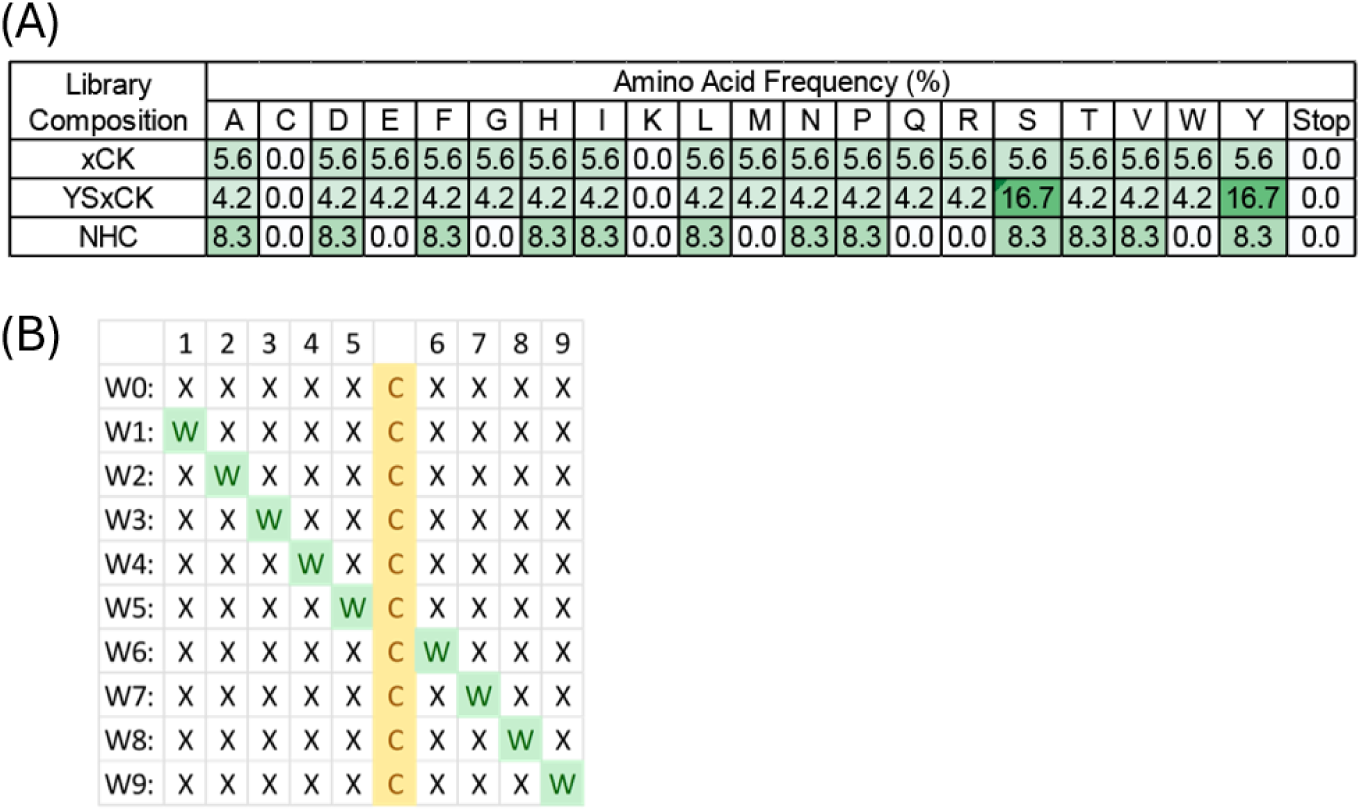
Library compositions and NHC:1W diagram. (A) Theoretical amino acid frequency for each of the three library compositions prior to sorting. (B) A graphical representation of the mutant loop region of the sub-libraries composing the NHC:1W library. Other than the W0 sublibrary, which has no W encoded in it, each sublibrary has one Trp in the mutant loop. The remainder of residues are encoded by the NHC codon.

**Figure S4.**
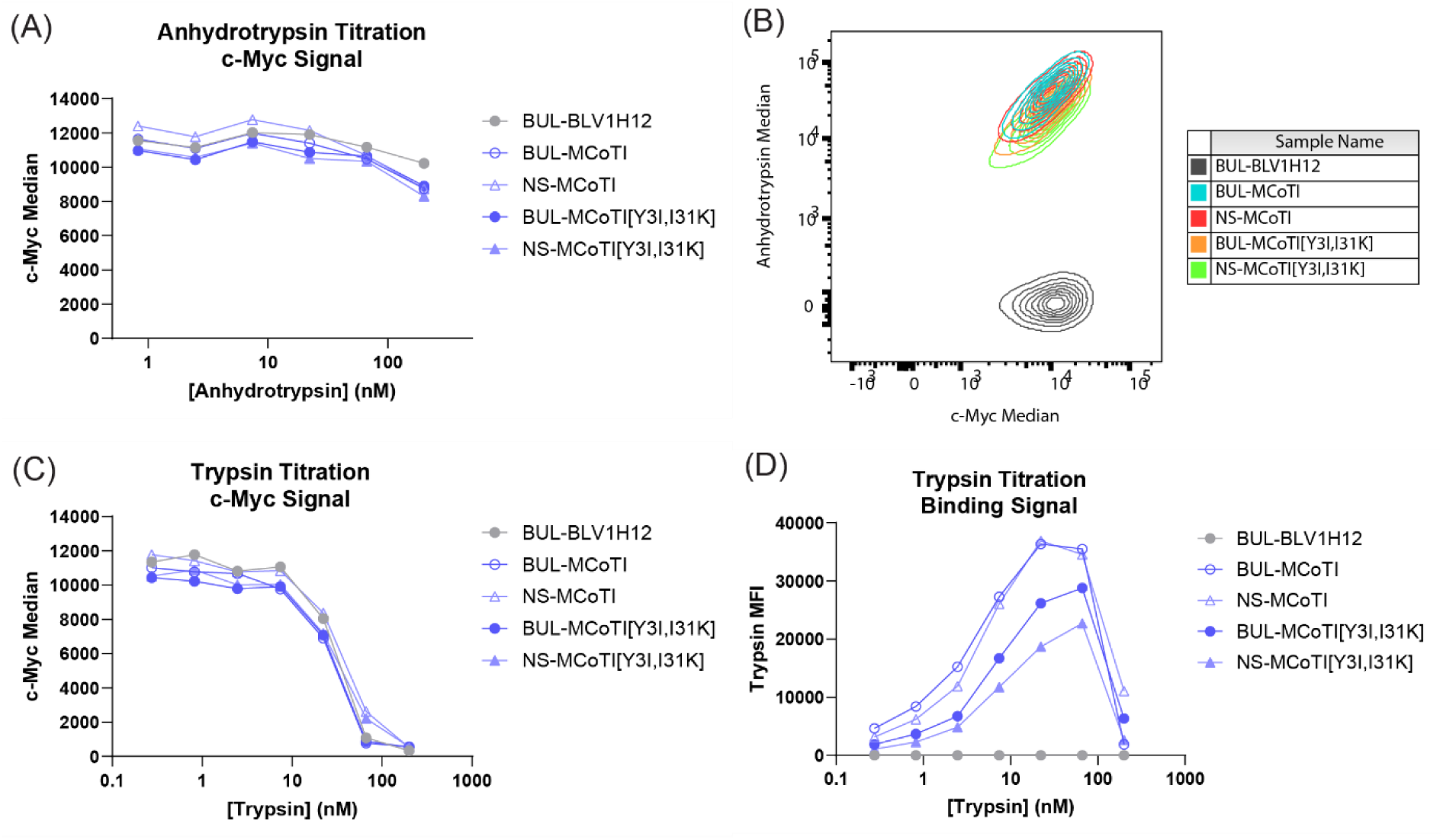
Anhydrotrypsin and Trypsin Titration Plots. (A) The c-Myc median signal for the anhydrotrypsin titration shown in Fig 1C. (B) The overlaid contour plots of the 200 nM conditions from Fig 1C. (C) The c-Myc signal for a trypsin titration with the same clones. (D) Trypsin binding signal for a trypsin titration.

**Figure S5.**
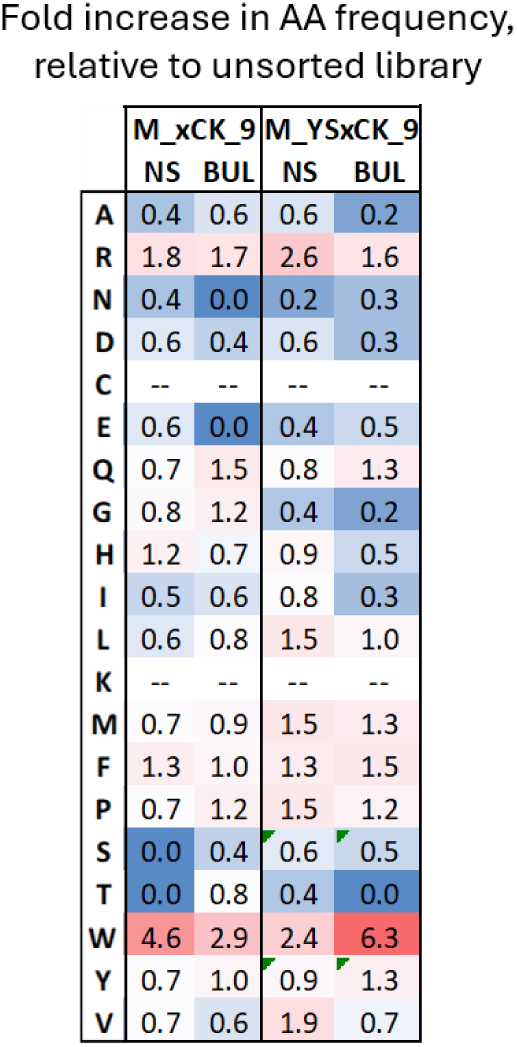
Amino acid enrichment profiles in a highly nonspecific sorted library. A table recording the fold increase in amino acid frequency relative to the unsorted library for NS-xCK, BUL-xCK, NS-YSxCK, and BUL-YSxCK after unsuccessful sorts against mCD45. Red indicates higher frequency and blue indicates lower frequency.

**Figure S6.**
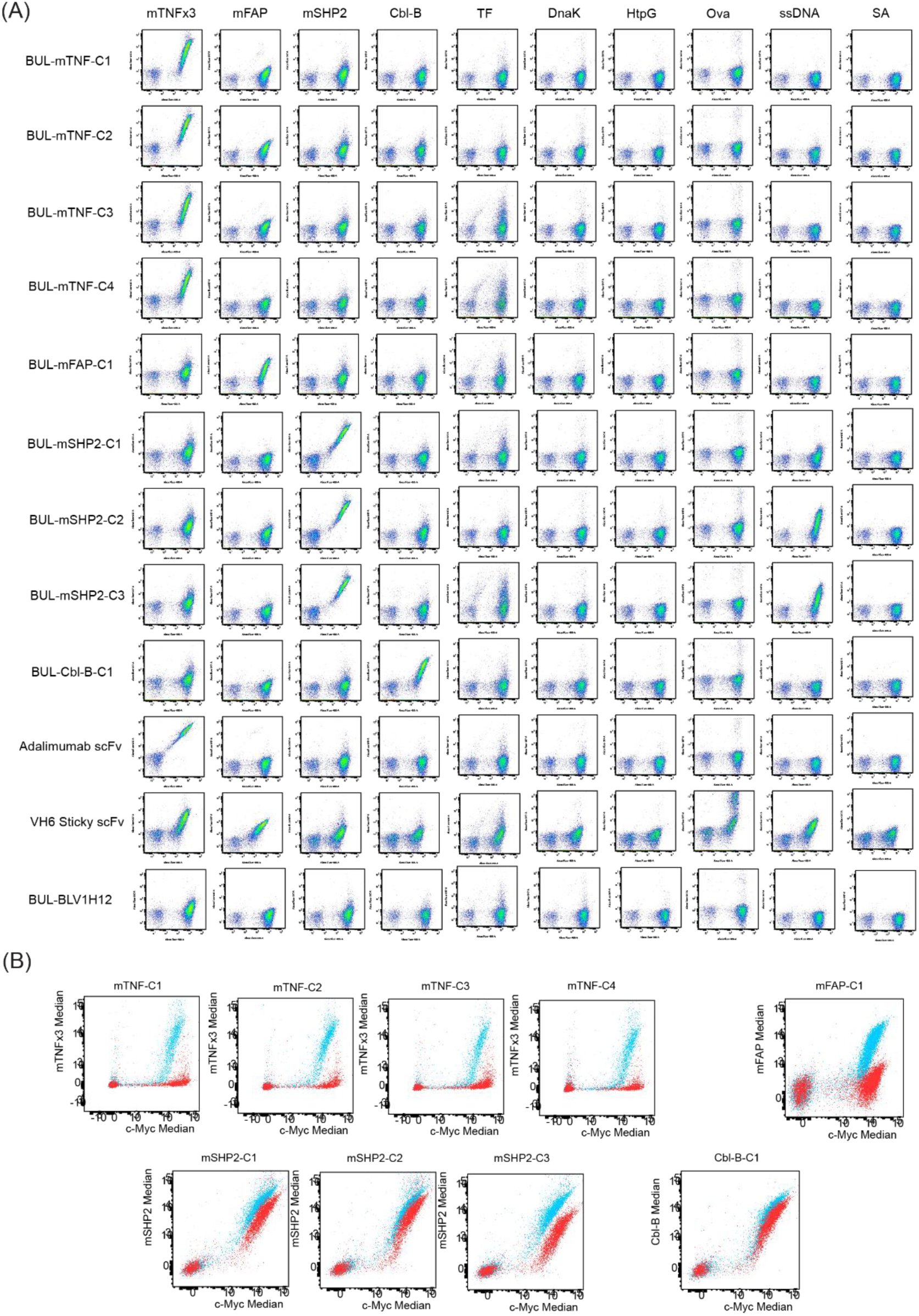
Dot plots for the specificity panel and BUL and NS naïve clones. (A) Dot plots for the specificity panel in Fig 2F. X-axis is c-Myc median and Y-axis is antigen binding signal. The clones that were used for normalization are included in the bottom two rows. (B) An overlay of BUL (light blue) and NS (red) naïve clones at high antigen concentration (500 nM mTNFx3, 1 uM mFAP, 3 uM mSHP2, and 5 uM Cbl-b).

**Figure S7.**
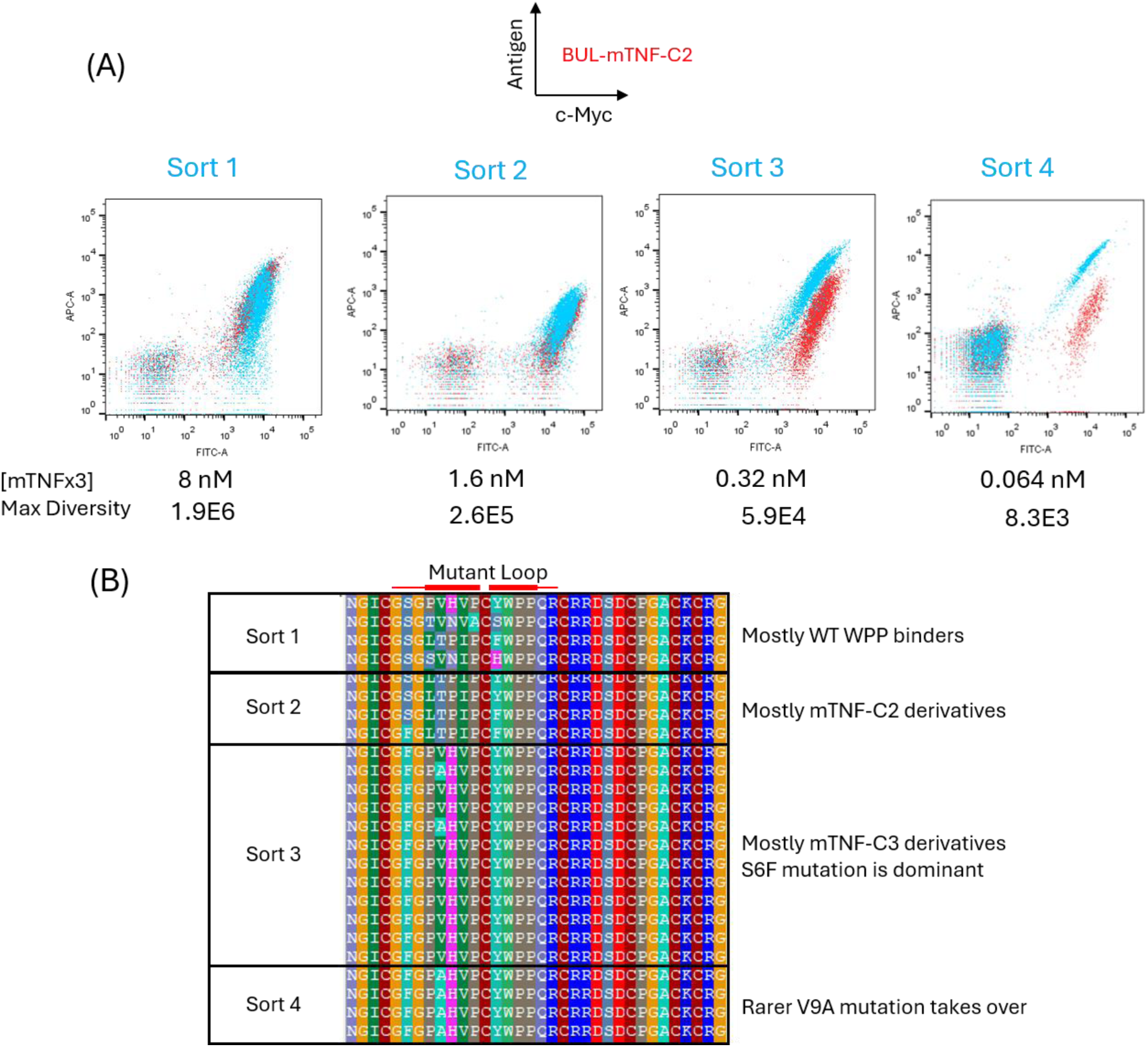
Sequence enrichment in the pooled mTNF hit epPCR sorts. (A) Consecutive sort populations of the mTNF epPCR library are shown on flow cytometry plots, where the x-axis is c-Myc signal and the y-axis correlates to antigen binding signal. The sort populations are shown in blue, while the highest affinity naïve clone (BUL-mTNF-C2) is displayed in red as a reference to show sort progress. The mTNFx3 concentration used for the sort and the maximum diversity of the sorted library each round is listed under the plots. (B) A small sample of sequences were analyzed from each sort population. The mutant loop is noted above the chart with a thick red line, while the portions of L6 and L1 that were not mutated in the naïve libraries are covered with a thin red line. Interpretations of each sequence pool are included on the right side.

**Figure S8.**
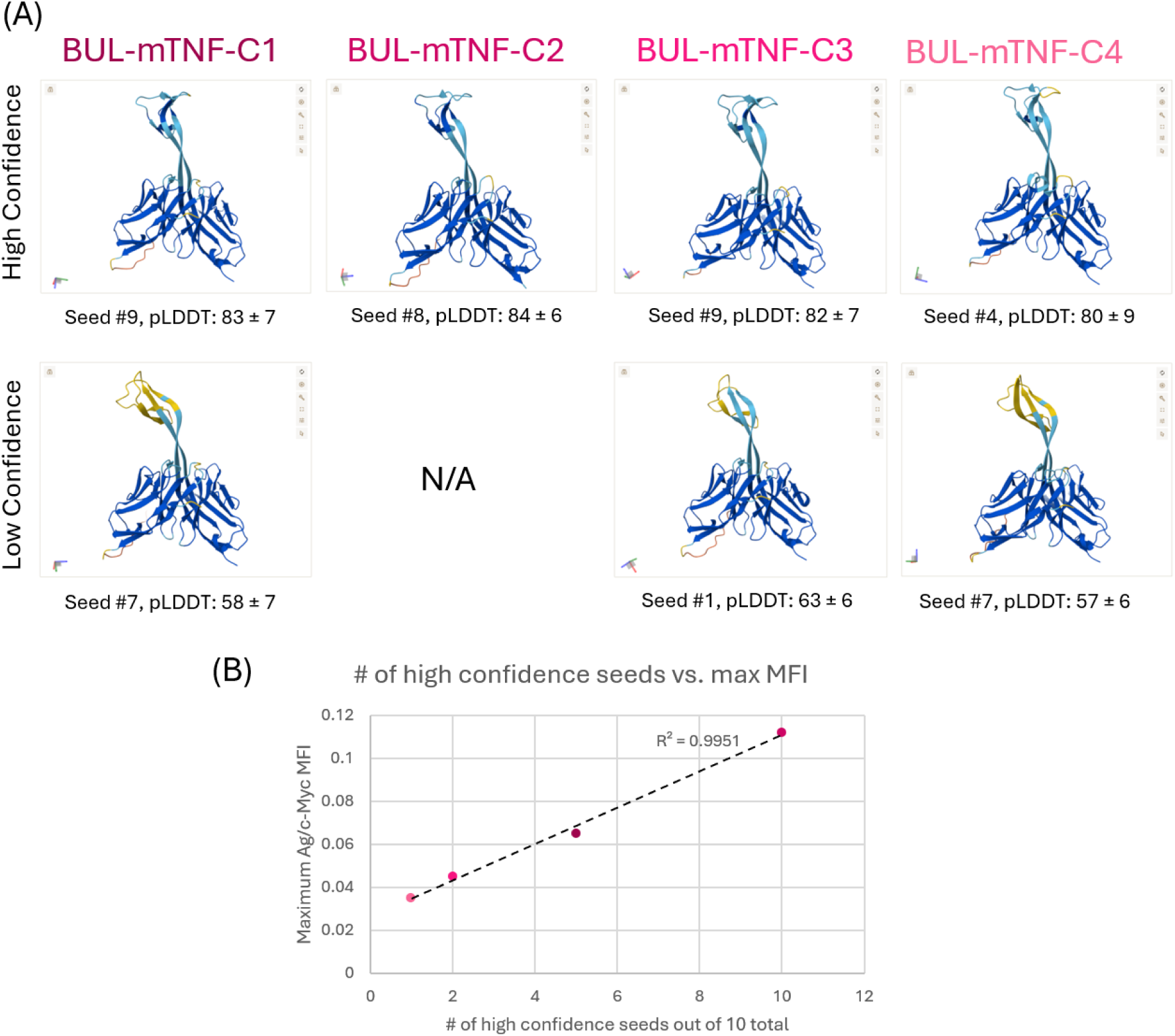
BUL naïve hit predictions assume similar knottin folds. (A) A matrix showing the highest confidence AlphaFold3 predictions of a given BUL mTNF naïve hit in the top row, and the highest pLDDT predictions of the low confidence seeds for that same BUL naïve clone. The seed number and the pLDDT of that seed are listed under each image. BUL-mTNF-C2 did not have any predictions under the 70 pLDDT cutoff. (B) The number of high confidence seeds out of 10 total AlphaFold3 seeds per naïve binder are plotted on the x-axis, with the maximum antigen/c-Myc signal plotted on the y-axis. The colors of the dots correspond to the colors of the names of the BUL hits. BUL-mTNF-C1 = 5/10 seeds, BUL-mTNF-C2 = 10/10 seeds, BUL-mTNF-C3 = 2/10 seeds, and BUL-mTNF-C4 = 1/10 seeds.

**Figure S9.**
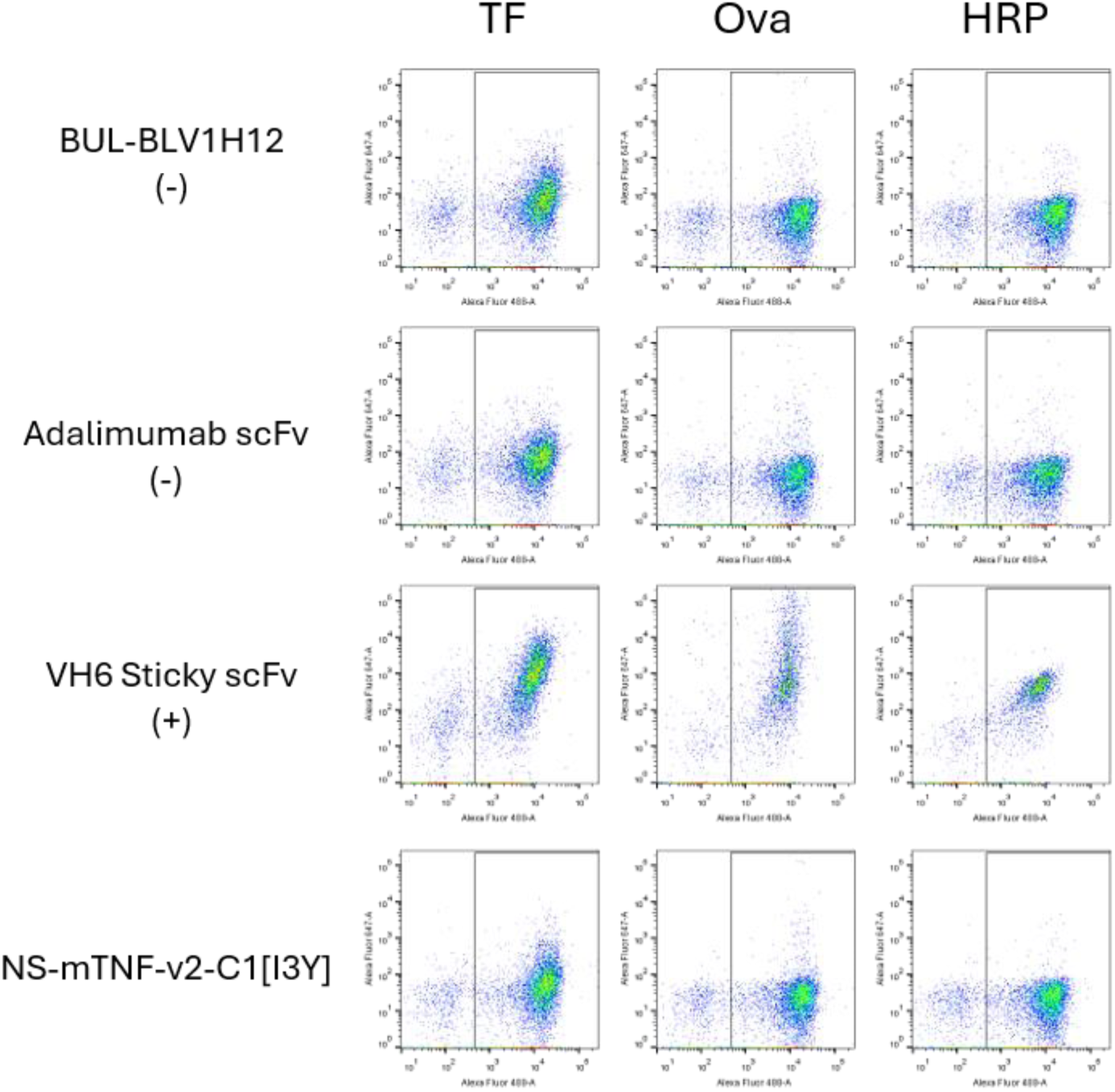
Miniature specificity panel for NS-mTNF-v2-C1[I3Y]. Small specificity panel for NS-mTNF-v2-C1[I3Y] against biotinylated TF, Ova, and HRP. BUL-BLV1H12 and Adalimumab scFv are negative controls for nonspecificity and VH6 Sticky scFv is a strong positive control.

**Figure S10.**
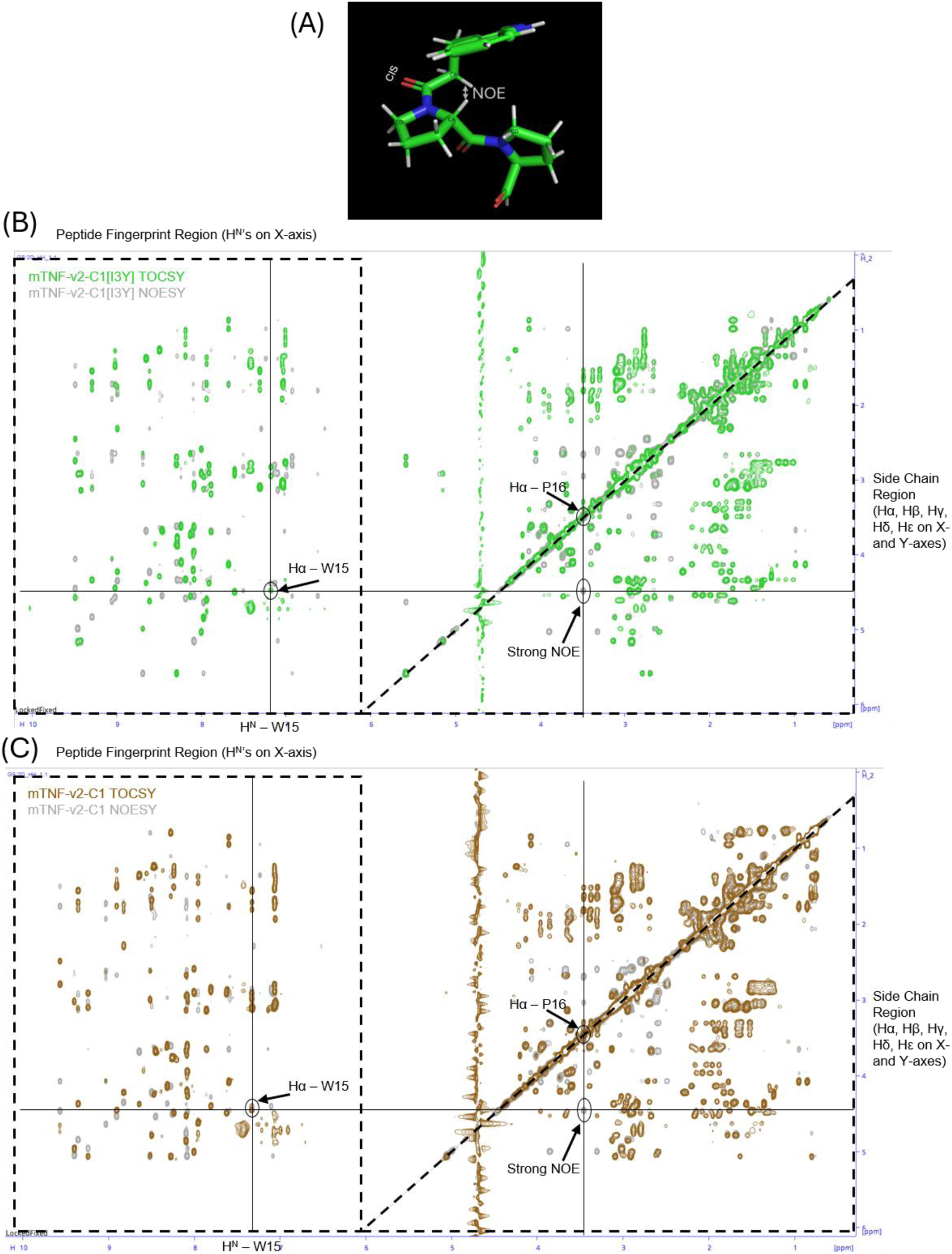
2D NMR Data verifies the cis peptidyl proline bond between W15 and P16 in mTNF-v2-C1[I3Y] and mTNF-v2-C1. (A) A stick representation of the WPP motif, showing the NOE that should occur (gray lines) if the WPP motif is in the W-P cis omega bond orientation. (B) The 2D spectra for mTNF-v2-C1[I3Y]. TOCSY is shown in green and NOESY is shown in gray. The alpha hydrogens of W15 and P16 were identified and their NOE signal is circled. (C) The 2D spectra for mTNF-v2-C1. TOCSY is shown in brown and NOESY is shown in gray. The alpha hydrogens of W15 and P16 were identified and their NOE signal is circled.

**Figure S11.**
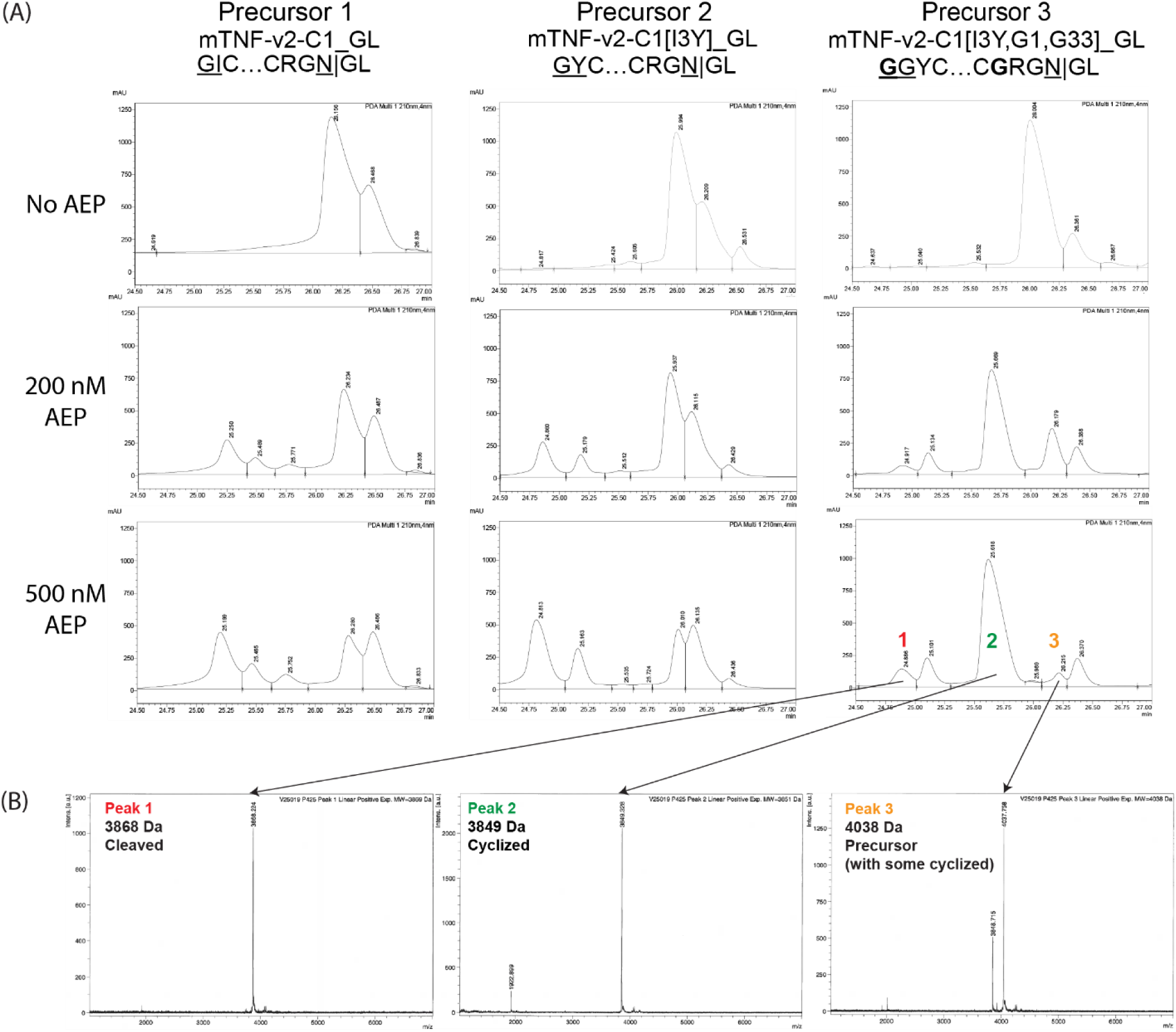
Cyclization Optimization. (A) Three cyclotide precursor variants of mTNF-v2-C1[I3Y] were reacted with increasing concentrations of activated [C247A]OaAEP1_b_ (AEP). The label underneath their names represents the changes made to the termini of the cleaved loop 5. (B) Each of the peaks from the precursor 3 + 500 nM AEP reaction were fractionated and run on MALDI and the masses of the species were identified.

**Figure S12.**
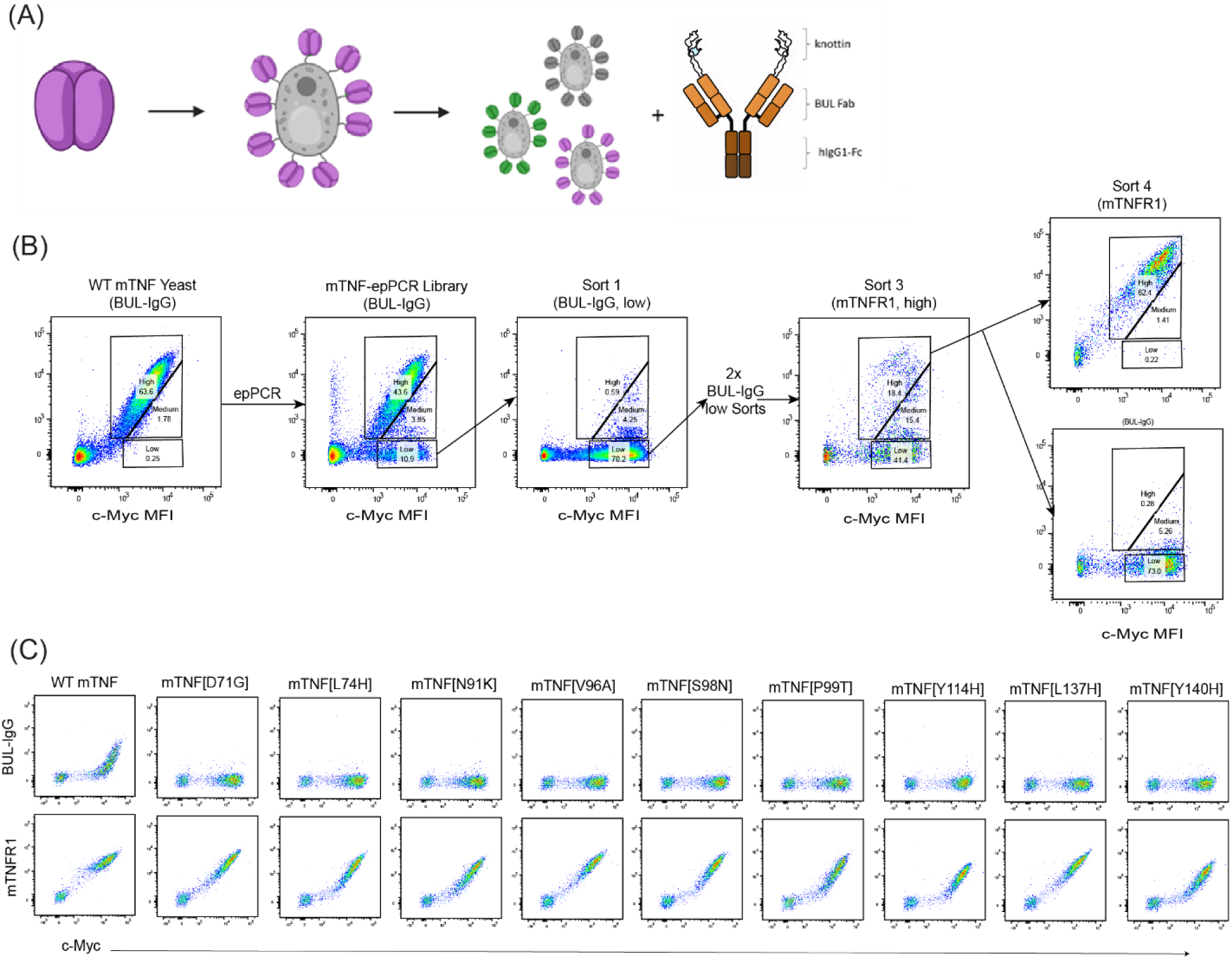
Epitope mapping of mTNF on yeast. (A) Epitope Mapping Workflow: Monomeric mTNF was displayed with yeast surface display, then the YSD plasmid DNA was mutated into a library using error prone PCR. The epPCR mTNF yeast library was screened against a BUL-mTNF-v2-C1-IgG (also written as BUL-IgG) or mTNFR1. (B) High MFI, medium MFI, and low MFI populations were sorted into separate tubes. This sort strategy was repeated twice more, before the low MFI population was positively sorted against mTNFR1 to ensure enrichment of mTNF mutants that maintain the ability to form a trimer complex. (C) The top row shows the ability of the BUL-mTNF-v2-C1-IgG to bind to yeast surface displayed WT mTNF and the most abundant isolated ablating mutants. The bottom row shows the same yeast populations screened against mTNFR1.

**Table S1.** Predicted contacts between mTNF and mTNF-v2-C1[I3Y]. The AlphaFold3 prediction of mTNF in complex with mTNF-v2-C1[I3Y] was uploaded to the RING server [52] and assessed using strict bond cutoffs (3.9 Å hydrogen bond donor acceptor distance, 2.5 Å hydrogen bond H-acceptor distance, 6.5 Å pi-pi stacking centers distance, 0.01 van der Waals radii intersection fraction). The hydrogen bond, pi-pi stacking, and van der Waals interactions are recorded.

| Hydrogen Bonds |  |  |  | Pi-Pi Stack |  |  |  | van der Waals |  |  |
| **#** | **Source** | **Target** |  | **#** | **Source** | **Target** |  | **#** | **Source** | **Target** |
|---|---|---|---|---|---|---|---|---|---|---|
| **1** | A/9/ALA | C/145/GLU |  | **1** | A/15/TRP | B/72/TYR |  | **1** | A/6/PHE | B/76/THR |
| **2** | A/13/CYS | B/74/LEU |  |  |  |  |  | **2** | A/6/PHE | B/136/ASN |
| **3** | A/14/TYR | B/139/LYS |  |  |  |  |  | **3** | A/8/PRO | C/145/GLU |
| **4** | A/15/TRP | B/72/TYR |  |  |  |  |  | **4** | A/9/ALA | C/145/GLU |
| **5** | A/29/ALA | B/136/ASN |  |  |  |  |  | **5** | A/12/PRO | B/74/LEU |
|  |  |  |  |  |  |  |  | **6** | A/13/CYS | B/74/LEU |
|  |  |  |  |  |  |  |  | **7** | A/14/TYR | B/73/VAL |
|  |  |  |  |  |  |  |  | **8** | A/15/TRP | C/109/GLU |
|  |  |  |  |  |  |  |  | **9** | A/15/TRP | C/111/LYS |
|  |  |  |  |  |  |  |  | **10** | A/15/TRP | C/112/PRO |
|  |  |  |  |  |  |  |  | **11** | A/29/ALA | B/135/VAL |

